# Bridging *in vitro*, organoid, *ex vivo*, and *in vivo* models reveals divergent lipid nanoparticle performance for mRNA delivery

**DOI:** 10.64898/2026.12.18.775160

**Authors:** Weiran Li, Juliette Pulman, Luca Paoletti, Bruno G. De Geest, Utku Özbulak, Lucas Oorlynck, Malia Edwards, Stefaan C. De Smedt, Lies De Groef, Koen Raemdonck, Deniz Dalkara, Katrien Remaut

## Abstract

Lipid nanoparticles (LNPs) are the leading nonviral carriers for messenger RNA (mRNA) delivery and are now being adapted for retinal gene therapy. Candidate formulations are typically selected in immortalized cell lines, on the assumption that monolayer transfection predicts delivery to the intact retina. Here, we have screened ten mRNA-LNPs, composed of five ionizable lipids each paired with helper lipid DSPC or DOPE, in retinal cell lines, human retinal organoids, and bovine retinal explants, and compared each model against mouse retina after subretinal injection. DOPE-containing LNPs transfected cell lines best, whereas DSPC-containing LNPs were superior in organoids, explants, and *in vivo*. Cell uptake was efficient throughout, but in explants it was uncoupled from protein expression, indicating intact tissue imposes post-uptake barriers that monolayers do not. *In vivo*, expression localized to retinal pigment epithelium and Müller glia, with some formulations also reaching photoreceptors without targeting ligands. Inflammatory and structural responses were formulation-dependent and were anticipated by no in vitro model, although 20 ng mRNA per eye achieved expression without overt toxicity. Tissue-based models, unlike cell lines, ranked formulations concordantly with in vivo, although tolerability was revealed only in vivo. We propose a tiered screening cascade that selects on delivery in tissue models and confirms safety *in vivo*.

## Introduction

Messenger RNA (mRNA) has emerged as an appealing therapeutic modality as it enables rapid, and transient protein expression. Inherited retinal diseases (IRDs) are a genetically heterogeneous group of disorders and a leading cause of irreversible blindness across the age spectrum(1–4). But the neural retina remains among the most difficult tissues to transfect(5).

The retinal gene therapy landscape is currently dominated by adeno-associated virus (AAV) vectors, which support long-lasting transgene expression in photoreceptors and retinal pigment epithelium (RPE) (6–9). But AAV delivery is constrained by an intrinsic packaging limit of ∼5 kb, by vector immunogenicity that restricts re-dosing, and by prolonged transgene expression, which may not be ideal for applications such as genome editing(10, 11).

Lipid nanoparticles (LNPs) provide a non-viral strategy for delivering mRNA to retinal cells and offer a complementary profile to AAV. They can pack large RNA cargos, support rapid cytoplasmic expression and degradation, and are more manageable to repeated administration and dose adjustment. The clinical validation and scalable manufacturing of mRNA-LNP technologies further support their development for ocular applications(12, 13).

Realizing this potential in the retina depends critically on selecting LNP formulations. Unlike systemic delivery, where circulation and hepatic uptake strongly shape nanoparticle fate(14–16) , retinal delivery is governed by a series of route-dependent physical and cellular barriers, including the vitreous humor, the inner limiting membrane, the outer limiting membrane, and the RPE, whose composition and thickness differ substantially across species and between healthy and degenerating retina(17–21). Beyond this physical inaccessibility, the terminally differentiated state of the retina and low endocytic activity further limit cellular uptake and cytoplasmic delivery of mRNA-loaded LNPs(22). Also, the dense packing and specialized morphology of the photoreceptors make them particularly difficult to reach. These differences can substantially change LNP distribution and cellular access. LNP performance is also highly formulation-dependent: ionizable lipid chemistry, PEG-lipid identity and density, helper lipid composition, and surface properties each affect transfection efficiency, cell-type tropism, biodistribution, and inflammatory responses, in ways that are difficult to predict from formulation properties alone(23–30).

The models used to make triage decisions capture different aspects of this complexity, but none of them fully reproduce the *in vivo* retina. Two-dimensional cell lines are scalable and quantitative but lack the tissue architecture, extracellular matrix, and diffusional barriers that determine *in vivo* behavior; *in vitro* LNP transfection performance in such cell lines therefore does not necessarily translate *in vivo*(31–33). *Ex vivo* retinal explants preserve laminar architecture and the relevant barriers but have limited viability and are typically rodent-, bovine-, or donor-derived, constraining throughput(34–37). Human retinal organoids offer patient-relevant genetics, laminated neural retina, and photoreceptor populations, but lack vasculature, mature RPE apposition, and immune components(36, 38–40). *In vivo* mouse studies remain essential for evaluating retinal distribution, expression, and tolerability, yet they are low-throughput, and inter-species differences(41) can complicate translation, including differences in ILM thickness between mice and primates(17). For subretinal delivery, differences in ocular size and retinal anatomy also affect the relative scale and distribution of subretinal blebs across species(42–44). However, most published retinal LNP studies thus far rely on a single model(45–52) despite the complementary strengths required to come to a conclusion. A more comprehensive assessment of multiple LNPs across different models could help to evaluate whether formulation efficacy and safety are maintained across models.

Here, we address this gap by evaluating a structured library of ten LNPs, composed of five ionizable lipids each paired with two helper lipids (DSPC and DOPE) and formulated with identical eGFP mRNA cargo, across three cell lines, mature hiPSC-derived retinal organoids, bovine *ex vivo* retinal explants, and mouse retina following subretinal administration (**Fig. 1 a-d**). We quantified transfection efficiency, cell-type tropism, and tissue response at each tier and directly compared the resulting formulation rankings. Three findings emerged from this study. First, cell-line ranking poorly predicted tissue-scale performance: While *in vitro* cell culture consistently favored DOPE as helper lipid, DSPC emerged as the better performing helper lipid in organoids*, ex vivo* explants and *in vivo*. Second, at a reduced dose of 20 ng mRNA per eye, subretinal injection of LNPs resulted in eGFP expression in Müller glia and RPE cells as the dominant cell types, while some LNPs achieved delivery to photoreceptors, a cell type previously reported to require targeted peptide functionalization(52). Third, *in vivo* injection of LNP induced mild, non-persistent inflammation and retinal thinning. Together, our results identify SM-102/DSPC as a translation-ready lead for subretinal mRNA delivery, establish a bridging-model framework that improves the predictive value of preclinical LNP ranking, and more broadly support the positioning of mRNA–LNPs as a compelling approach for retinal gene therapies that require transient delivery.

**Figure 1.**
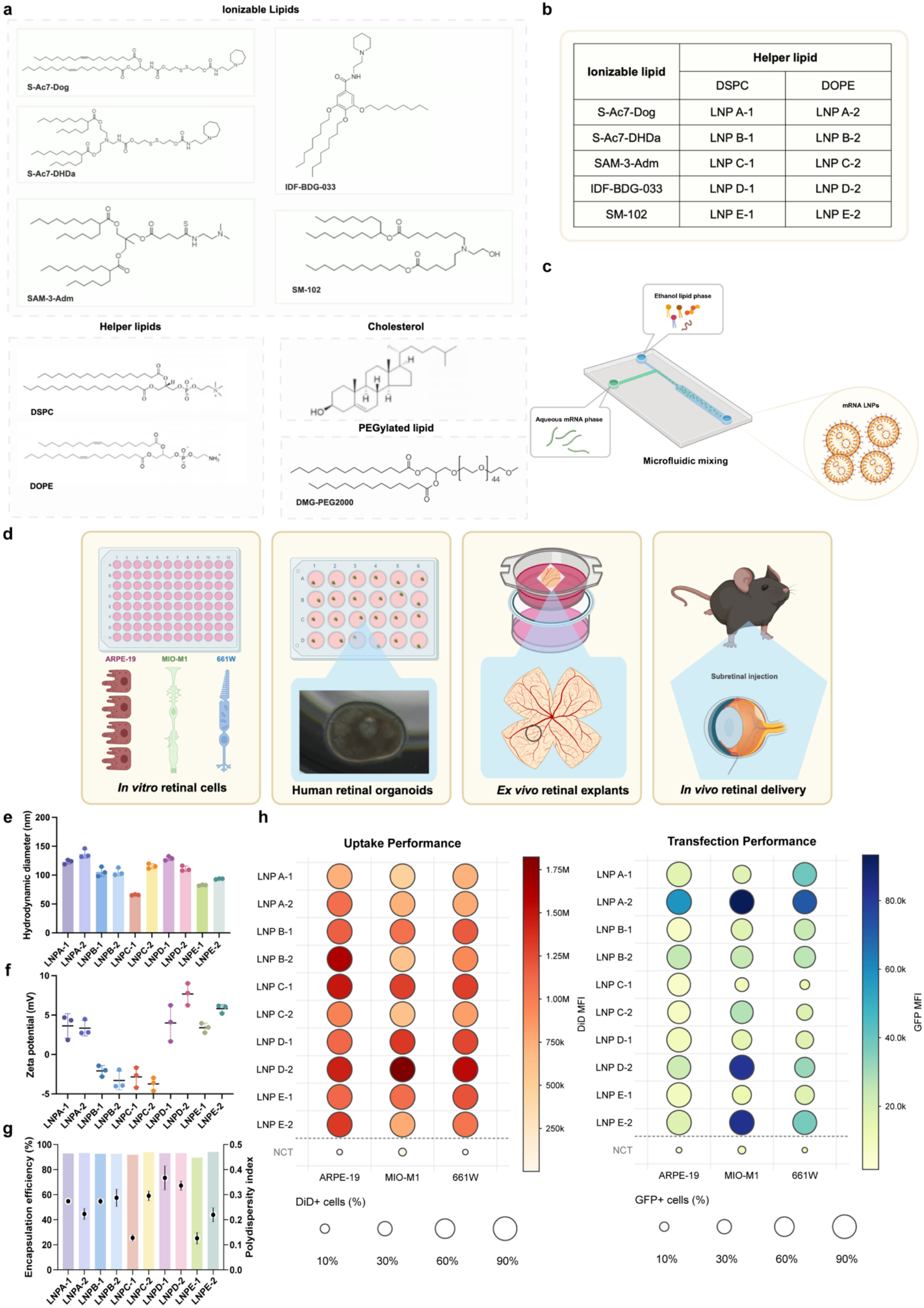
Design, physicochemical characterization, and *in vitro* screening of the mRNA-LNP library. (a) Chemical structures of the lipid components: five ionizable lipids (A, S-Ac7-Dog; B, S-Ac7-DHDa; C, SAM-3-Adm; D, IDF-BDG-033; E, SM-102), two helper lipids (DSPC, “-1“; DOPE, “-2”), cholesterol, and DMG-PEG2000. (b) Combinatorial library layout. Each ionizable lipid was paired with either DSPC or DOPE to yield 10 formulations (A-1 through E-2). (c) Schematic of T-junction microfluidic mixing. An ethanolic lipid phase and an aqueous eGFP-mRNA phase are combined at the junction, driving rapid nanoprecipitation into LNPs. (d) Screening cascade across four progressively more physiological platforms: (1) 2D retinal cell lines (ARPE-19, MIO-M1, 661W); (2) mature iPSC-derived human retinal organoids; (3) bovine *ex vivo* retinal explants; and (4) mouse subretinal injection *in vivo*. (e) Hydrodynamic diameter (nm) of the 10 LNPs measured by dynamic light scattering. (f) Zeta potential (mV) of the 10 LNPs. (g) Encapsulation efficiency (%) and polydispersity index of the 10 LNPs. (h) Bubble heatmap summarizing cellular uptake and eGFP transfection of the 10 LNPs in ARPE-19, MIO-M1, and 661W cells at 24 h after exposure to 0.1 µg mRNA per well, quantified by flow cytometry. Rows, formulations ordered A-1 to E-2; columns, cell lines. *Left,* uptake: bubble area is proportional to the percentage of DiD⁺ cells and color encodes DiD mean fluorescence intensity (MFI); larger bubbles indicate a greater fraction of LNP-positive cells and darker color indicates stronger per-cell signal. *Right,* transfection: bubble area is proportional to the percentage of GFP⁺ cells (breadth of functional transfection) and color encodes GFP MFI (depth of expression). Data in (e–g) are mean ± SD of *n* = 3 independent formulation batches. Data in (h) are from *n* = 3 independent wells per condition, representative of 3 independent experiments.

## Results

### Design and characterization of a combinatorial mRNA-LNP library for retinal delivery

A central question in ocular mRNA delivery is how to prioritize screening platforms, *in vitro* cell lines, retinal organoids, and *ex vivo* explants, to identify LNPs most likely to perform after subretinal injection, and which of these readouts best predicts *in vivo* behavior in the mouse retina. To address this, we designed a structured library of 10 LNPs spanning five ionizable lipids (S-Ac7-Dog(53), S-Ac7-DHDa(54), SAM-3-Adm(55), IDF-BDG-033(56), and SM-102, the latter lipid used in the clinically approved mRNA-LNP vaccine Spikevax as a benchmark) paired with two helper lipids (DSPC and DOPE), together with cholesterol and DMG-PEG2000 (**Fig. 1a, b**).

LNPs were produced by T-junction mixing (**Fig. 1c**), encapsulating eGFP mRNA, and labeled with DiD, a nonspecific lipophilic fluorescent dye that incorporates into lipid phase, to enable biodistribution tracking. Hydrodynamic diameter of DOPE-containing particles were slightly larger than their DSPC counterparts. LNP C-1 (SAM-3-Adm/DSPC) was the smallest at 65.7 ± 0.8 nm, and LNP A-2 (S-Ac7-Dog/DOPE) the largest at 137.2 ± 7.9 nm (**Fig. 1e**). Zeta potentials ranged from −3.7 to +7.7 mV: particles formulated with S-Ac7-Dog, IDF-BDG-033, or SM-102 carried a slightly positive surface charge, whereas those with S-Ac7-DHDa or SAM-3-Adm were slightly negative (**Fig. 1f**). Encapsulation efficiency exceeded 89% across all ten formulations (**Fig. 1g**).

### Cell-line screening ranks DOPE-containing LNPs highest across retinal cell types

To profile the ten-formulation library across retinal cell types, we screened each LNP on three cell lines representative of subretinal delivery targets: ARPE-19 (human retinal pigment epithelium), MIO-M1 (human müller glia), and 661W (mouse cone photoreceptor-like).

Across all formulations and all three cell lines, more than 99% cells were DiD⁺, indicating particle uptake by nearly all cells at this dose (**Fig. 1h**, **Supplementary Fig. 1a**). Uptake magnitude, measured by mean fluorescence intensity (MFI), was more discriminating and varied by both cell type and formulation. Within each LNP pair, DOPE led to higher MFI in ARPE-19 cells, except for LNP C. In MIO-M1 cells, DOPE resulted in higher cell uptake for LNP A and LNP D, while in 661W cells, DOPE only increased internalization for LNP D (**Supplementary Fig. 1b**), demonstrating cell- and formulation dependent effects of the helper lipid on uptake behavior.

Transgene expression varied across cell lines and LNP formulations, both in the GFP⁺% cells and in GFP MFI. Except for LNP C, DOPE-containing formulations consistently resulted in higher MFI compared to their DSPC counterparts in the three cell lines (**Fig. 1h, Supplementary Fig. 1c, d**).

Cross-formulation ranking on the composite heatmap revealed a clear disconnect between uptake and transfection (**Fig. 1h**). The LNP D-1/D-2 pair delivered the highest uptake but only intermediate GFP expression, whereas the A-1/A-2 pair showed the weakest uptake yet the strongest GFP expression. Conversely, C-1/C-2 were poor on both readouts (**Fig. 1h**). This dissociation suggests that steps downstream of internalization, such as endosomal escape or intracellular mRNA release, may govern expression efficiency in these cell lines. It should be noted that LNP C1, which was the smallest LNP, was also the weakest of the cohort,

To evaluate the contribution of helper lipids in subsequent assays, we compared matched formulation pairs containing either DSPC or DOPE. Six LNPs were selected for further study: A-1 and A-2 as the best in-house transfection performers, C-1 and C-2 as the weakest in-house performers, retained to test whether cell-line ranking predicts more physiologically relevant readouts, and E-1 and E-2 as SM-102-based formulations.

### Human retinal organoids show LNP transfection of Müller glia and photoreceptors

Next, the six lead LNPs were evaluated in retinal organoids as a three-dimensional model that recapitulates the cellular diversity and laminar organization of the human retina. Human iPSCs were differentiated into retinal organoids and matured to day 150, at which point photoreceptor and Müller glia populations are well established and transcriptionally mature(38). Because published protocols for mRNA-LNP transfection of retinal organoids are limited, we first performed a dose titration on the SM-102 benchmark (LNP E-1), which offers the most reproducible reference baseline, at 3, 5, and 10 µg mRNA per organoid(57). Robust GFP expression was already achieved at the lowest dose, 3 µg (**Fig. 2a**), which we therefore adopted for the six-formulation screen to maximize the dynamic range for cross-LNP comparison.

**Figure 2.**
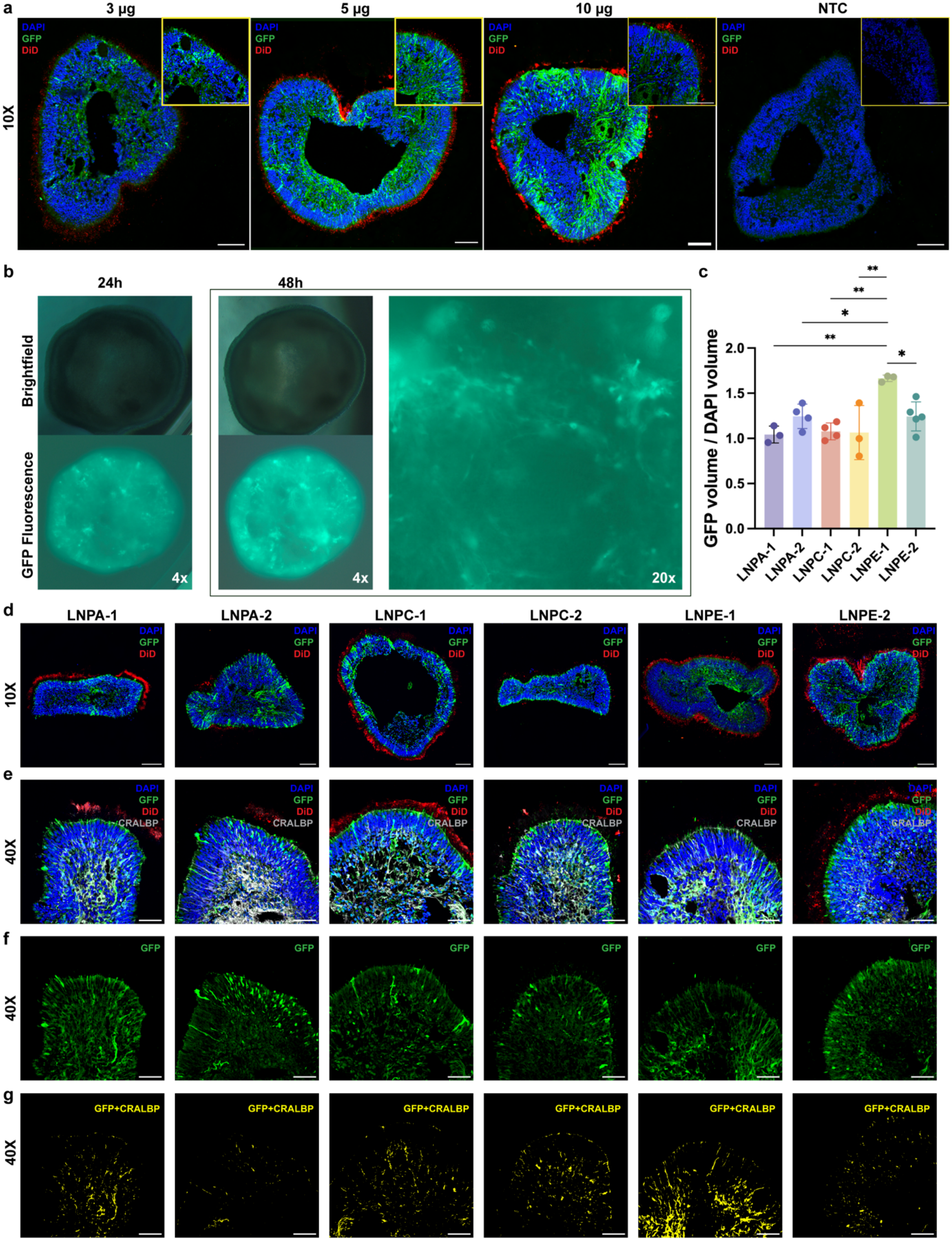
Dose titration and LNP screening in human iPSC-derived retinal organoids. (a) Dose titration for LNP E-1 at 3, 5, and 10 µg mRNA per organoid, fixed 48 h after transfection. DAPI, nuclei (blue); GFP, transgene expression (green); DiD, LNP biodistribution (red). 10× overview; scale bar, 100 µm. 40× inset (upper right); scale bar, 100 µm. (b) Representative live images of organoids at 24 h and 48 h after transfection, shown in brightfield and GFP epifluorescence channels. 24 h, 4×; 48 h, 4× and 20×. (c) Quantification of GFP⁺ volume normalized to DAPI⁺ volume for six LNP formulations (A-1, A-2, C-1, C-2, E-1, E-2) at 3 µg mRNA per organoid, 48 h after transfection. Data are mean ± SD; *n* = 3–5 independent organoids per condition. Kruskal–Wallis test with Dunn’s post-hoc correction; \**p* < 0.05, \*\**p* < 0.01, \*\*\**p* < 0.001. (d) Representative overview confocal images of cryosectioned organoids for the six formulations at 48 h. 10× magnification, scale bar, 100 µm. (e, f, g) Representative high-magnification confocal images of cryosectioned organoids 48 h after treatment with the six LNP formulations. All images were acquired at 40x magnification and show the same field within each formulation, scale bar, 100 µm. **(e)** Merged channels: DAPI, nuclei (blue); GFP, transgene expression (green); DiD, LNP biodistribution (red); CRALBP, Müller glia marker (grey). **(f)** GFP channel alone. **(g)** GFP and CRALBP channels overlaid to show colocalization.

Brightfield imaging showed intact outer segment structures, comparable to untreated controls, indicating that the treatment was well tolerated at this dose. GFP fluorescence was detectable at 24 h and intensified by 48 h across all six formulations, with the GFP signal becoming more broadly distributed throughout the organoids. Higher magnification revealed elongated cell bodies extending fine apical and radial processes (representative images from LNP C-1 were shown in **Fig. 2b**).

Organoids were fixed at 48 h for cryosectioning and immunohistochemistry. All six formulations produced strong GFP signal on overview images (**Fig. 2d**, green signal). Quantifying GFP volume normalized to DAPI volume (n = 3–5 organoids per condition), LNP E-1 gave the highest expression, significantly greater than the other five formulations **(Fig. 2c).** Confocal co-staining with CRALBP confirmed transfection of Müller glia **(Fig. 2e, f).** Colocalization of GFP and CRALBP signals, visible as a yellow overlap, was predominantly observed in the basal region of the organoids (**Fig. 2g**). Notably, DSPC-containing formulations exhibited a greater CRALBP-positive transfected area than their DOPE-containing counterparts. Moreover, cells with characteristic outer-segment-bearing morphology identified transfected photoreceptors (**Fig. 2e, f**).

Analysis of LNP biodistribution revealed that the majority of residual LNPs accumulated at the outer surface of the organoids. Nevertheless, a fraction of the particles penetrated into the organoids tissue as GFP signal can be observed beyond the organoid periphery, (**Fig. 2d, e,** red signal).

### Efficient LNP uptake does not yield transgene expression in bovine retinal explants

In parallel, we tested the same six formulations on bovine *ex vivo* retinal explants, a model that preserves the intact neural retina. 5 mm explants were isolated from bovine eyes and LNPs were applied to the photoreceptor-facing side (RPE removed), that would be exposed after subretinal injection. 24 h later, retinas were dissociated and the cell suspension analyzed by flow cytometry (**Fig. 3a**).

**Figure 3.**
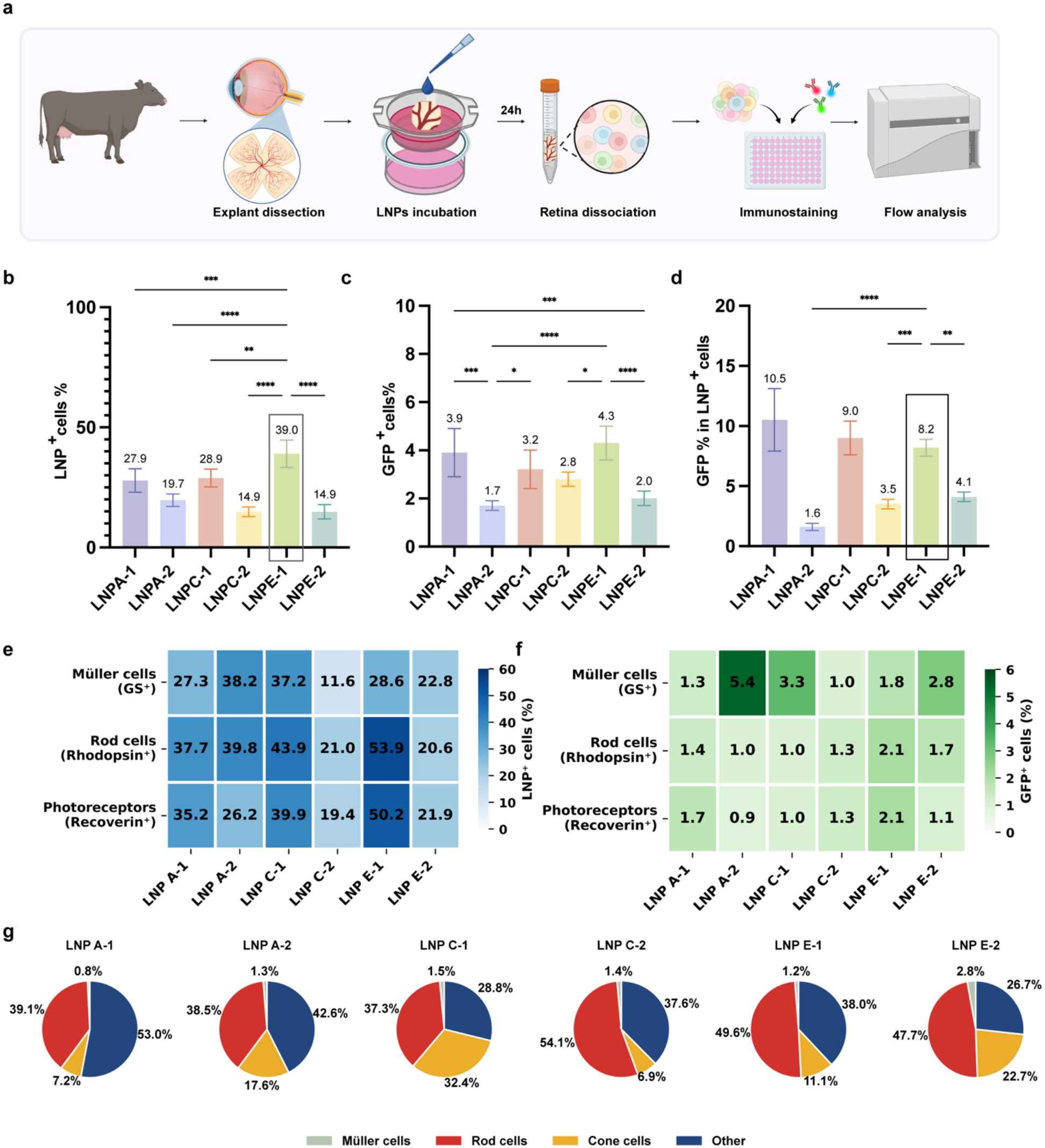
*Ex vivo* screening of mRNA-LNPs on bovine retinal explants. (a) Schematic of the *ex vivo* pipeline. Retinal explants (5 mm punches, photoreceptor side apical, RPE removed) were dissected from fresh bovine eyes, exposed to LNPs for 24 h, dissociated into single-cell suspensions, immunostained for cell-type markers, and analyzed by flow cytometry. (b) Overall LNP uptake across the six formulations, quantified as the percentage of DiD⁺ cells within the total dissociated retinal cell population. One-way ANOVA with Dunnett’s post-hoc test, each formulation vs. LNP E-1. (c) Overall GFP expression across the six formulations, quantified as the percentage of GFP⁺ cells within the total dissociated retinal cell population. One-way ANOVA with Tukey’s post-hoc test for all pairwise comparisons. (d) Functional conversion efficiency, defined as the percentage of GFP⁺ cells within the DiD⁺ population. This reflects the fraction of LNP-internalized cells that successfully translated the delivered mRNA. Statistical analysis as in (b). (e) Heatmap of cell-type-specific LNP uptake. Values are the mean percentage of DiD⁺ cells within each antibody-defined cell population. (f) Heatmap of cell-type-specific GFP expression. Values are the mean percentage of GFP⁺ cells within each antibody-defined cell population. (g) Compositional breakdown of the DiD⁺ (LNP-positive) population for each formulation, shown as pie charts. Cell types were classified as Müller cells (GS⁺), rods (Rhodopsin⁺), cones (Recoverin⁺ Rhodopsin⁻), or other (negative for all three markers). Because Recoverin labels both rods and cones, the cone fraction was derived by subtracting the Rhodopsin⁺ fraction from the total Recoverin⁺ population. Cell types in (e–g) were identified by immunostaining for Glutamine Synthetase (GS; Müller cells), Rhodopsin (rods), and Recoverin (rods and cones combined). Data in (b–d) are mean ± SD; *n* = 3–8 independent retinal explants per condition. Individual replicate values and standard deviations for (e, f) are provided in Figure S2. \**p* < 0.05, \*\**p* < 0.01, \*\*\**p* < 0.001; ns, not significant.

DSPC-containing formulations achieved higher LNP⁺ cell frequencies than their DOPE counterparts, with LNP E-1 the highest (39.0%) and LNP C-2 and E-2 the lowest (14.9%, **Fig. 3b**). DiD MFI followed a different pattern, with LNP A-2, LNP C-1 and LNP E-1 having high MFI and LNP C-2 having the lowest one (**Supplementary Fig. 2a, b**), indicating that the extent of cellular association (∼percentage of cells internalizing LNPs) and the intensity of nanoparticle uptake (∼number of LNPs per cell) were not tightly coupled across formulations.

In contrast to the cell-line and organoid readouts, transfection was low across all six formulations in the *ex vivo* explants. LNP E-1 again ranked highest but reached only 4.3% GFP⁺ cells (**Fig. 3c**). When analysing GFP⁺ frequencies only within the LNP⁺ cell subpopulation, it became clear that only a fraction of cells that internalized LNPs, actually made the eGFP protein (**Fig. 3d),** with DSPC containing LNPs (A-1, C-1, E-1) resulting in a transfection yield of maximally 10,5%, while their DOPE counterparts (A-2, C-2 and E-2) consistently performed worse, with a maximal transfection yield of about 4% (**Fig. 3d**). This dissociation between substantial particle uptake and poor protein expression suggests that the *ex vivo* retinal environment imposes barriers to intracellular mRNA translation that are not captured by cell-line or organoid models.

Co-staining with lineage markers further identified the transfected populations. LNP-associated signal and GFP expression were detected in glutamine synthetase⁺ Müller glia, rhodopsin⁺ rod photoreceptors and recoverin⁺ photoreceptors. Across these populations, uptake was generally greater for DSPC-containing formulations than for their DOPE-containing counterparts. However, this pattern wasn’t accompanied by consistently greater transgene expression, which remained low across all formulations (**Fig. 3e, f**). Analyzing the composition of the LNP⁺ population across formulations, rod photoreceptors were the dominant recipients of particle uptake across all six LNPs, while Müller glia received the smallest share (**Fig. 3g, Supplementary Fig. 2c and d**), reflecting the numerical predominance of rods in the bovine retina as well as their surface accessibility to apically applied particles.

Cryosectioning and immunohistochemistry showed only sparse GFP signal but detectable DiD particle signal within the retina (**Supplementary Fig. 2e**), consistent with the flow cytometry results. These findings indicate that particles reached the retinal tissue, whereas one or more subsequent steps required for transgene expression, including cellular uptake, endosomal escape, cytosolic mRNA release and translation, may have been inefficient. These processes may have been compromised by the substantial post-mortem delay associated with the explant model.

In general, the *ex vivo* retinal explant model yielded a distinct performance profile from those observed in either conventional cell culture assays or retinal organoids, suggesting that formulation ranking is highly dependent on the biological model used.

### *In vivo* subretinal delivery in mice shows mRNA expression but substantial inflammation following administration of LNPs at a 200 ng dose

To assess whether the lead LNPs identified through *in vitro* studies translated into effective mRNA expression *in vivo*, we conducted a pilot subretinal injection study using the four top-performing formulations from the *in vitro* screen (LNP A-1, LNP A-2, LNP E-1, and LNP E-2), each encapsulating eGFP mRNA at a benchmark dose of 0.2 µg per eye(52). Injections were delivered unilaterally, with the contralateral eye left untreated as an internal control. Micron IV fundus imaging at 2- and 7-days post-injection revealed eGFP fluorescence and still DiD presence with all four formulations (**Supplementary Fig. 3a**), and immunostaining of cryosectioned retinas localized eGFP signal predominantly to Müller glia and the RPE monolayer (**Supplementary Fig. 3b**).

However, eGFP expression was accompanied by a pronounced inflammatory response. Optical coherence tomography (OCT) revealed leukocyte infiltration in the vitreous across all formulations, mirroring the inflammatory profile we previously reported for intravitreal LNP delivery(45). Increased hyperreflective cells for all LNP formulation at dpi 2 and retinal thinning at dpi 7 for LNP E-1 and LNP E-2 (**Supplementary Fig. 4a–c**), together with structural disruption evident on nearly three-quarters of the immunostained eyes (**Supplementary Fig. 3b**, disrupted retinal morphology), confirmed that the 0.2 µg dose elicited retinal toxicity that outweighed its transfection benefit, motivating the dose-reduction strategy described below. These safety findings prompted us to reduce the dose 10-fold, to 0.02 µg per eye, to test whether efficacy could be preserved.

### *In vivo* subretinal delivery at a reduced dose of 20 ng enable LNP transfection within the RPE, Muller cells and a few photoreceptors

While LNP E-1 consistently ranked among the top-performing formulations in both *in vitro* and *ex vivo* studies, LNP C-1 was selected because it ranked among the poorest performers *in vitro*. To assess whether the efficacy hierarchy established under *in vitro* and *ex vivo* conditions would be maintained *in vivo*, we administered LNP C-1, LNP E-1, and LNP E-2 by subretinal injection at 0.02 µg mRNA per eye. Animals were monitored longitudinally by Micron IV fundus imaging and OCT at 2 and 7 days post-injection and sacrificed on day 7. From each treatment arm, two eyes were processed for wholemount analysis of the neural retina and RPE, and the remaining 5– 7 eyes were cryosectioned and immunostained for confocal imaging (**Fig. 4a**). Fundus imaging confirmed eGFP expression (green) and LNP distribution (red) in all three formulations at both time points (**Fig. 4b**). Wholemount imaging revealed a consistent spatial signature of expression across the three LNPs. In RPE flatmounts, eGFP signal extended broadly, spanning more than two quadrants of the surface. In contrast, the remaining DiD-labeled LNPs are fairly limited at dpi 7 (yellow arrow). In neural retina wholemounts expression was restricted to a relatively small area co-localizing with the subretinal bleb, indicating limited spread of transgene expression within the neural retina (**Fig. 4c**). Higher-magnification imaging of the RPE flatmount resolved the characteristic hexagonal RPE monolayer expressing eGFP, with DiD-labelled LNP clusters (red) deposited between cells **(Supplementary Fig. 5a**). In the neural retina, eGFP-expressing cells were observed alongside a detectable DiD signal, demonstrating LNP-associated lipid delivery and transgene expression in this tissue. Both signals were more notable on the RPE side, highlighting preferential LNP-associated lipid retention in the RPE (**Supplementary Fig. 5b**). Despite this difference in nanoparticle distribution, productive transgene expression was detected in both tissues.

**Figure 4.**
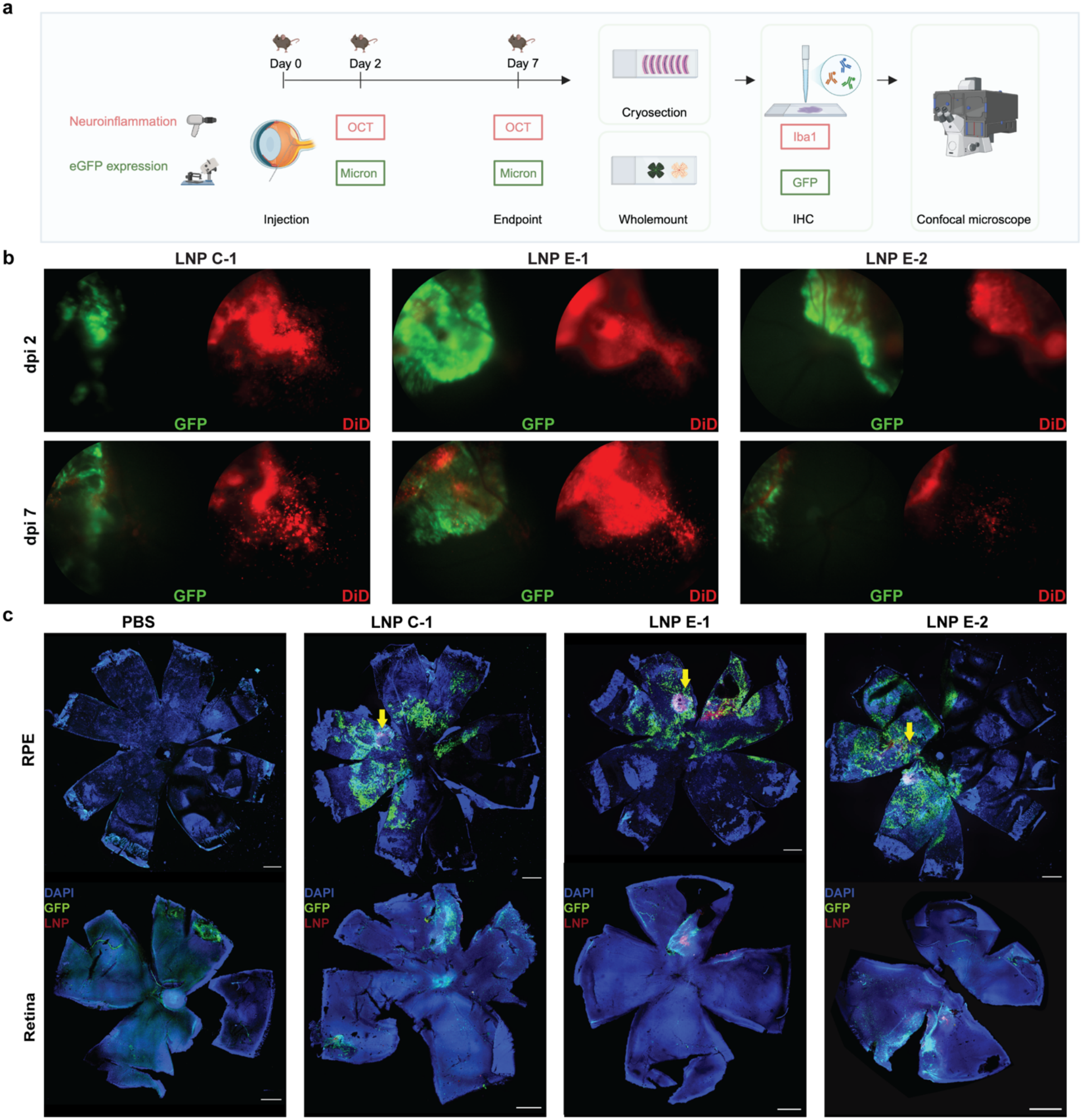
*In vivo* retinal expression landscape following subretinal delivery of LNP formulations at a 0.02 µg dose. (a) Schematic of the *in vivo* experiment. Mice received a unilateral subretinal injection of 0.02 µg mRNA formulated in LNP C-1, E-1, or E-2 on day 0. Fundus imaging (Micron IV) was used to monitor GFP expression on day 2 and day 7, and OCT was used to monitor neuroinflammation on day 2 and day 7. Eyes were harvested on day 7 and processed in parallel for cryosectioning and flatmount preparation, followed by immunohistochemistry and confocal imaging. (b) Representative Micron IV fundus images at day 2 and day 7 post-injection for each treatment group. GFP expression is shown in green; DiD-labeled LNP signal is shown in red. (c) Representative 10× flatmount confocal images showing the spatial distribution of GFP expression across the retina for each formulation. *Top,* RPE flatmounts. *Bottom,* neural retina flatmounts. Scale bar, 200 µm. DAPI, nuclei (blue); GFP, transgene expression (green); DiD, LNP biodistribution (red).

To resolve which cell populations account for this expression pattern and to quantify formulation-dependent efficacy, we next analyzed retinal cryosections by immunofluorescence. Representative overview confocal images from two eyes per formulation are shown in **Fig. 5a**. GFP-positive sections identified two distinct transfected cell populations: cells with Müller glia-like radial processes spanning the retinal thickness, and cells occupying the RPE monolayer (**Fig. 5a)**. The relative abundance of these populations, as well as the overall GFP signal intensity, varied between eyes and among sections from the same formulation groups. As illustrated in Fig. 5a for LNP E-1 (EYE 1), transfection of Müller glia was often most prominent near the subretinal injection site, whereas RPE expression extended over a broader area of the subretinal space.

**Figure 5.**
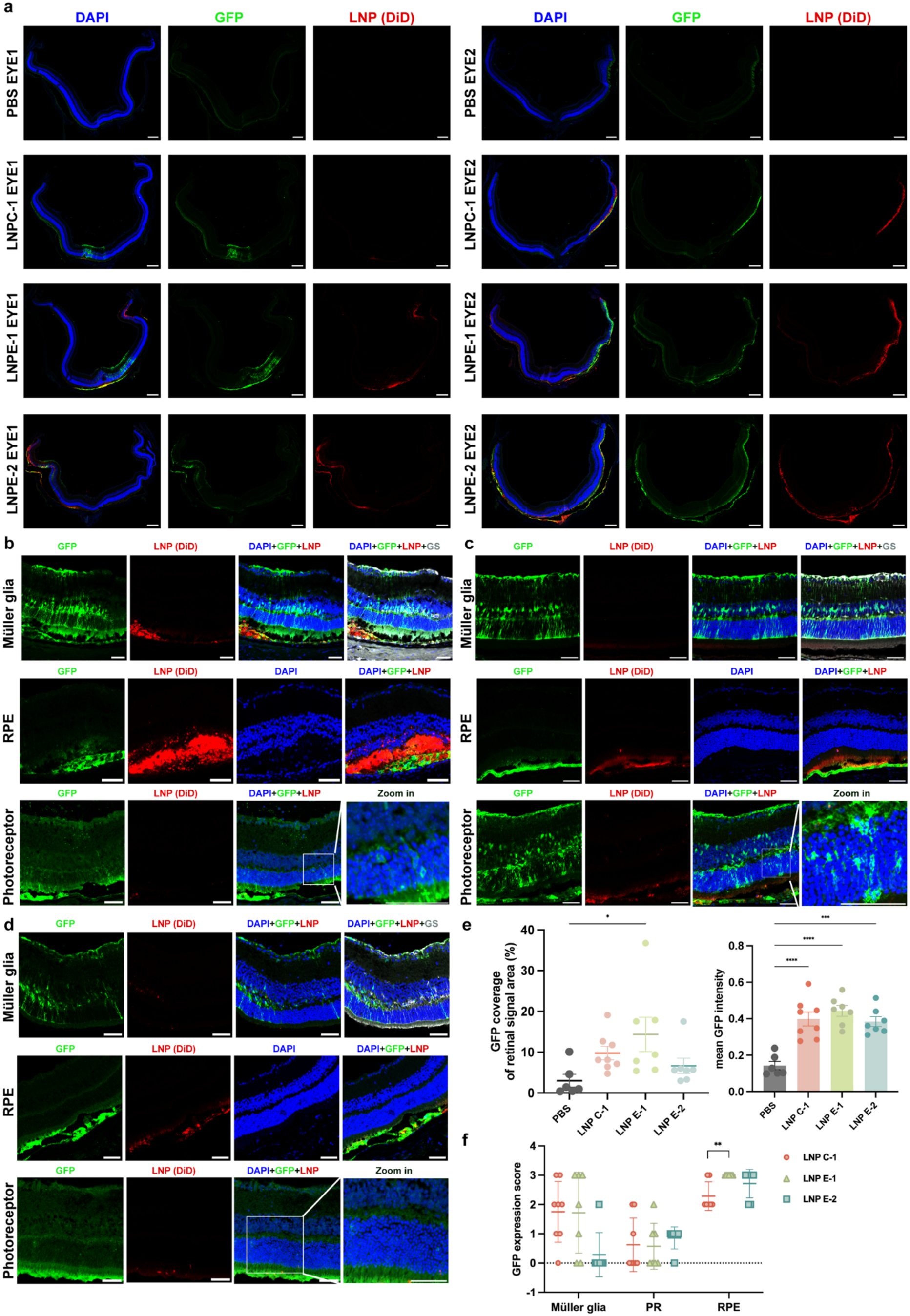
Cell-type specificity of *in vivo* retinal transfection following subretinal delivery of LNP formulations at a 0.02 µg dose. (a) Representative 10× confocal cross-sections showing GFP expression across retinal layers; two representative eyes are shown per treatment group. *Left,* merged (DAPI + GFP + DiD). *Middle,* GFP channel only. *Right,* DiD channel only. Scale bar, 200 µm. DAPI, nuclei (blue); GFP, transgene expression (green); DiD, LNP biodistribution (red). (b) Co-localization analysis of GFP expression following LNP C-1 delivery, shown across three retinal cell types at 40× magnification. Rows, top to bottom: Müller glia, retinal pigment epithelium (RPE) and photoreceptors. Top row (Müller glia), left to right: GFP, DiD, merged (DAPI + GFP + DiD) and four-channel overlay (DAPI + GFP + DiD + GS), confirming GFP expression in Müller glia. Middle row (RPE), left to right: GFP, DiD, DAPI and merged (DAPI + GFP + DiD), confirming GFP expression in RPE cells. Bottom row (photoreceptors), left to right: GFP, DiD, merged (DAPI + GFP + DiD) and magnified inset of GFP⁺ photoreceptors, identified by outer nuclear layer localization and cellular morphology. Scale bars, 50 µm. (c) As in (b), for LNP E-1. (d) As in (b), for LNP E-2. (e) Quantification of transfection outcomes across LNP C-1, E-1, E-2, and PBS. *Left,* GFP⁺ signal area as a percentage of retinal area, normalized to DAPI⁺ coverage within regions of interest across the retinal cross-section. *Right,* mean GFP fluorescence intensity within the transduction zone. (f) Semi-quantitative score of GFP expression per cell type (0 = no GFP⁺ cells of this type; 1 = rare, few scattered GFP⁺ cells; 2 = moderate, patchy or partial coverage across the transduction zone; 3 = abundant, majority of cells of this type within the transduction zone are GFP⁺). For (e) and (f), data are mean ± SEM; *n* = [5–7] eyes per group. One-way ANOVA with Dunnett’s post-hoc test, each formulation vs. PBS. \**p* < 0.05, \*\**p* < 0.01, \*\*\**p* < 0.001; ns, not significant.

Higher-magnification confocal imaging was used to determine the identity of eGFP-positive cells within the transduction zone. Glutamine synthetase (GS) co-staining confirmed Müller glia identity, and all three formulations produced robust GS⁺/eGFP⁺ populations (**Fig. 5b, c, d,** Müller glia). Consistent with the wholemount data, all three formulations also produced clear expression in the RPE, identifiable by the monolayer of eGFP^+^ cells apposed to the photoreceptor outer segments (**Fig. 5b, c, d,** RPE). Unexpectedly, eGFP expression was also detected in photoreceptors, identified by their localization within the outer nuclear layer and characteristic rod morphology. Relatively robust photoreceptor transfection was observed with LNP C-1 and LNP E-1, whereas only occasional labelled photoreceptors were detected following LNP E-2 administration (**Fig. 5b, c, d,** photoreceptor). At high magnification, we observed a subset of DiD⁺ clusters extended radially into the inner retina in localized regions for LNPE-2 whereas DiD was restricted to the ONL for LNP E-1 and limited to the RPE/Choroid for LNP C-1 (**Supplementary Fig. 6a**). Of note, **Fig 5** highlights the spatial heterogeneity of transgene expression following subretinal administration and underscores the importance of analyzing multiple sections and biological replicates to accurately assess LNP cell tropism and overall transfection performance.

Quantitative analysis of GFP coverage, calculated as the GFP⁺ retinal area normalized to DAPI signal, ranked the three formulations as LNP E-1 (14.4 ± 4.2, mean ± SEM) > LNP C-1 (9.8 ± 1.6) > LNP E-2 (6.7 ± 1.9), where only LNP E-1 differed significantly from the PBS control (p < 0.05, one-way ANOVA with Tukey’s post hoc) (**Fig. 5e**). Mean GFP intensity, normalized to DAPI intensity within the transduction zone, followed the same rank order, LNP E-1 (0.44 ± 0.03) > LNP C-1 (0.40 ± 0.04) > LNP E-2 (0.39 ± 0.03), and all three formulations differed significantly from the PBS control (**Fig. 5e**).

To further quantify cell-type specificity, GFP expression in each of the three target cell populations was semi-quantified. For Müller glia, the two DSPC-containing formulations (LNP C-1 and E-1) scored higher than the DOPE-containing LNP E-2. For photoreceptors, LNP C-1 and E-1 again scored higher than LNP E-2. For RPE cells, LNP E-1 and E-2 scored higher than LNP C-1, with LNP E-1 differing significantly from LNP C-1 (p < 0.01) (**Fig. 5f**). Notably, some photoreceptors were effectively transduced by LNP C-1 and E-1 in the absence of any targeting ligand, suggesting that these formulations can access and support transgene expression in this cell population.

### *In vivo* subretinal delivery at a reduced dose of 20 ng still induce some structural damage and inflammation

We aimed to quantify the safety at 0,02 µg, by assessing inflammation and retinal integrity longitudinally by OCT on days 2 and 7 post-injection. Representative OCT B-scans of the vitreous compartment for each LNP and the PBS control on days 2 and 7 are shown in **Fig. 6a**. At day 2, treatment with LNP E-1 and LNP C-1 resulted in significantly higher hyperreflective cell counts than PBS (307 ± 228, p < 0.01, and 252 ± 105, p < 0.05, respectively, **Fig. 6b**). LNP E-2 also showed a numerically higher count than PBS (232 ± 48), although the difference was not statistically significant. By day 7, cell counts had declined for all three formulations: LNP E-1 and E-2 returned to near-PBS baseline (109 ± 46 and 100 ± 45, respectively), whereas LNP C-1 cleared more slowly and remained elevated above PBS (180 ± 86, p < 0.05) (**Fig. 6b**). Total neural retinal thickness was then measured at six perpendicular positions relative to the optic nerve head (±200, ±400, ±600 µm) and averaged (**Fig. 6c**). At day 2, LNP E-2-injected eyes showed significant thinning relative to PBS (235 ± 40 µm, p < 0.01), while LNP C-1 (268 ± 22 µm) and LNP E-1 (286 ± 19 µm) were comparable to PBS controls. At day 7, LNP E-2 remained the thinnest (218 ± 41 µm), followed by LNP C-1 (227 ± 37 µm) and LNP E-1 (249 ± 28 µm) **(Fig. 6d)**. Thinning was globally localized to the injection site for all three formulations **(Fig. 6e)**.

**Figure 6.**
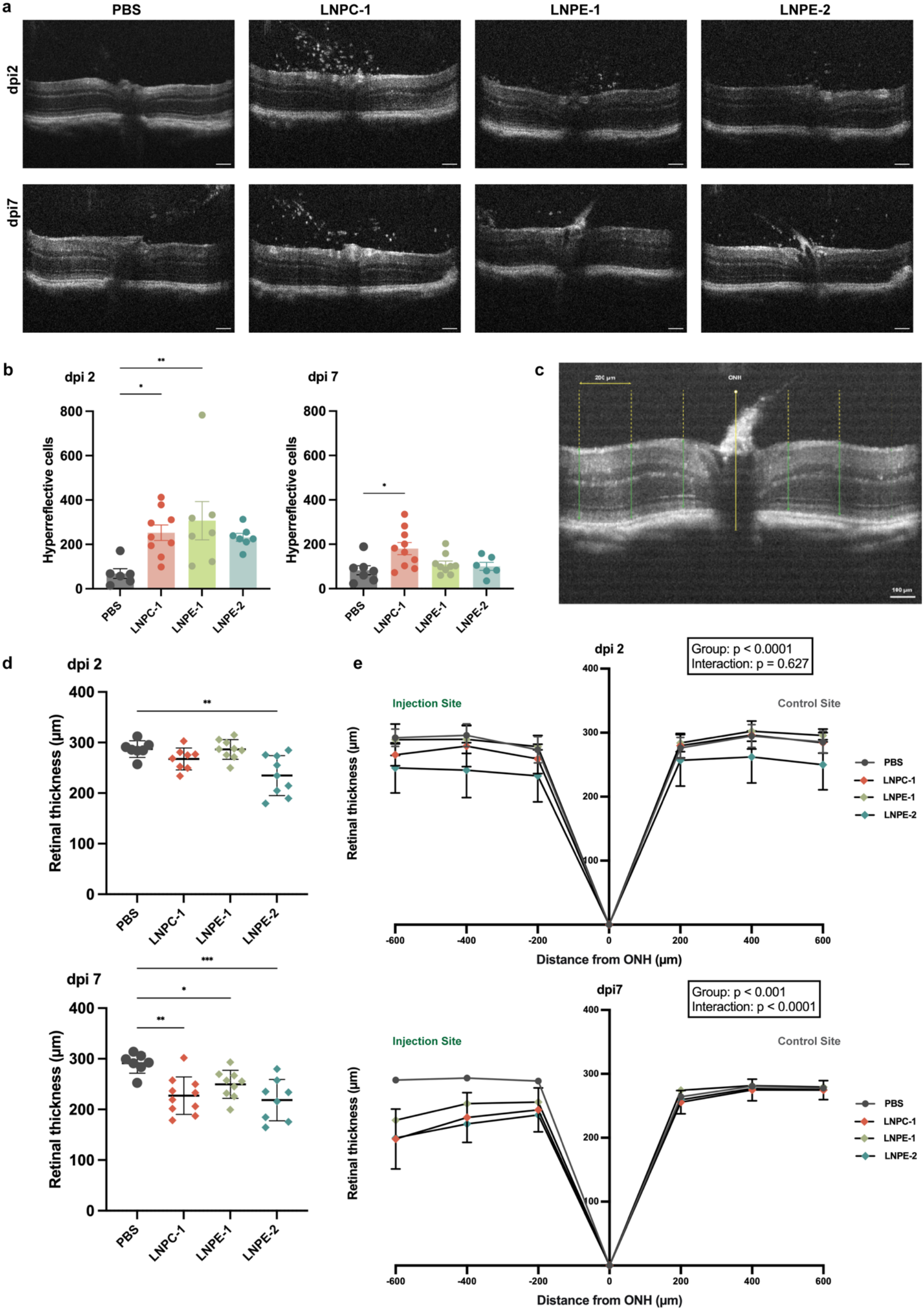
Longitudinal safety assessment by OCT following subretinal delivery of LNP formulations at a 0.02 µg dose. (a) Representative OCT B-scans of PBS, LNP C-1, E-1, and E-2 at day 2 and day 7 post-injection. Infiltrating leukocytes in the vitreous were identified as hyperreflective puncta near the vitreoretinal surface. Scale bar, 100 µm. (b) Quantification of vitreous infiltrating leukocytes from OCT B-scans at day 2 (*n* = 6–9 eyes per group) and day 7 (*n* = 6–10 eyes per group) post-injection. (c) Schematic illustrating the retinal thickness measurement strategy. The optic nerve head (ONH, yellow) served as the anatomical reference. Six vertical guidelines (green) were placed at 200 µm intervals, three on each side of the ONH. Retinal thickness was measured manually at each guideline using the straight-line tool, drawn perpendicular to the retinal layers from the internal limiting membrane (ILM) to the outer border of the neural retina, excluding the RPE. Scale bar, 100 µm. (d) Injection-side neural retinal thickness at day 2 (*n* = 7–9 eyes per group) and day 7 (*n* = 7–10 eyes per group) post-injection, averaged across the three injection-side positions (−600, −400, and −200 µm from the ONH) after mirroring left eyes to match right-eye orientation. (e) Position-resolved neural retinal thickness at all six measurement points at day 2 (*n* = 7–9 eyes per group) and day 7 (*n* = 7–10 eyes per group) post-injection. Statistical analysis: linear mixed-effects model with eye as a random effect; Dunnett-adjusted comparisons vs. PBS. Data in (b, d, e) are mean ± SD. Each point represents one eye. Statistical analysis for (b, d): one-way ANOVA with Dunnett’s post-hoc test, each formulation vs. PBS. \**p* < 0.05, \*\**p* < 0.01, \*\*\**p* < 0.001; ns, not significant.

Together, the reduced-dose regime supports meaningful eGFP expression, but with still some structural and inflammatory damage at 20 ng, with LNP E-1 showing the most favorable balance between expression and tolerability.

### Immunostaining Reveals Retinal Immune and Glial Activation After Subretinal Delivery of LNPs at the 20 ng Dose

To further evaluate the inflammatory response to subretinal LNP administration, retinal sections were stained for ionized calcium-binding adaptor molecule 1 (IBA1), a marker of retinal microglia and macrophages, and glial fibrillary acidic protein (GFAP), a marker of reactive gliosis in Müller glia and astrocytes(58) 7 days after injection (Fig. 7). In PBS-treated eyes, IBA1-positive cells displayed the typical morphology and localization of resting retinal microglia, predominantly residing within the inner retinal layers with a ramified appearance characterized by thin, highly branched processes. In contrast, all LNP-treated groups exhibited evidence of microglial activation, as reflected by both morphological and spatial changes. IBA1-positive cells adopted a more amoeboid morphology with enlarged cell bodies and shortened processes, consistent with an activated state. Moreover, the distribution of IBA1-positive microglia was altered following nanoparticle exposure, with cells more frequently detected in the outer retinal layers and subretinal space rather than being predominantly localized to the plexiform layers, suggesting microglial migration associated with immune surveillance and phagocytic activity at the site of nanoparticle exposure (**Fig. 7a**).

**Figure 7.**
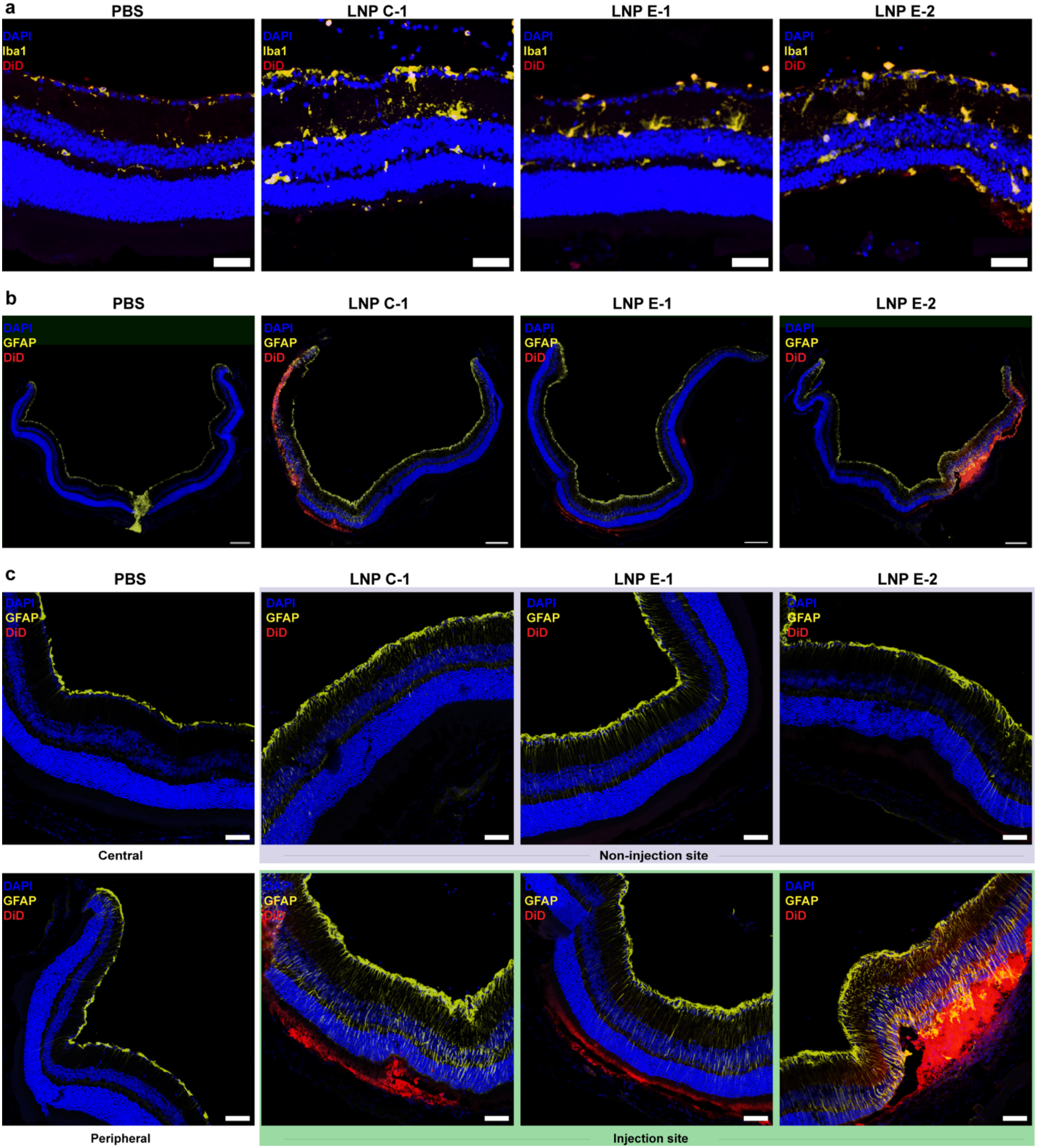
Immune and glial activation in the retina following subretinal delivery of LNP formulations at the 0.02 µg dose. (a) Representative confocal images of Iba1 immunostaining in retinal cryosections from PBS-, LNP C-1-, LNP E-1-, and LNP E-2-injected eyes at day 7 post-injection. 40×; scale bar, 50 µm. DAPI, nuclei (blue); Iba1, microglia and macrophages (yellow). (b) Representative confocal images of GFAP immunostaining in retinal cryosections from the same treatment groups at day 7 post-injection. 20×; scale bar, 200 µm. DAPI, nuclei (blue); GFAP, astrocytes and reactive Müller glia (yellow); DiD, LNP biodistribution (red). (c) Cropped higher-magnification views of the 20× images in (c), shown for each treatment group. *Top,* non-injection site within the same retina. *Bottom,* injection site. For the PBS group, which lacks a defined injection site, the top image shows central retina near the optic nerve head and the bottom image shows peripheral retina. Scale bar, 50 µm. DAPI, nuclei (blue); GFAP, astrocytes and reactive Müller glia (yellow); DiD, LNP biodistribution (red).

A clear response was also observed at the level of retinal glia. In PBS-injected eyes, GFAP expression was largely restricted to astrocytes located at the inner retinal surface, while Müller glial processes showed minimal staining. Following LNP administration, retinal GFAP immunoreactivity increased markedly, indicative of Müller glia activation and reactive gliosis. The increase was particularly evident in areas corresponding to the subretinal injection site, where GFAP-positive Müller cell processes extended throughout the retinal thickness (**Fig. 7b**). Higher-magnification images demonstrated enhanced GFAP expression in Müller glial radial processes adjacent to the LNP deposit, consistent with localized reactive gliosis in response to nanoparticle exposure (**Fig. 7c**).

Collectively, these findings demonstrate that subretinal delivery of LNP formulations elicits a localized retinal response characterized by activation and migration of microglia toward the outer retina, together with reactive Müller gliosis concentrated at the injection site.

## Discussion

The selection of LNP formulations for retinal mRNA delivery often begins with *in vitro* screening, as cell lines provide a convenient and relatively high-throughput way to identify promising candidates. However, how well these results can translate to the *in vivo* retina studies remains unclear. Recent studies have explored different strategies to improve retinal LNP delivery, including modifications to ionizable lipids, helper lipids, targeting ligands, and manufacturing approaches(47, 52, 57) but performance in the neural retina remains limited. In the present study, we evaluated a structured LNP library across four platforms: retinal cell lines, human iPSC-derived retinal organoids, bovine retinal explants, and mouse subretinal delivery. Together, these experiments revealed that LNP performance is highly context-dependent and that formulation rankings change across platforms (**Fig. 8**).

**Figure 8.**
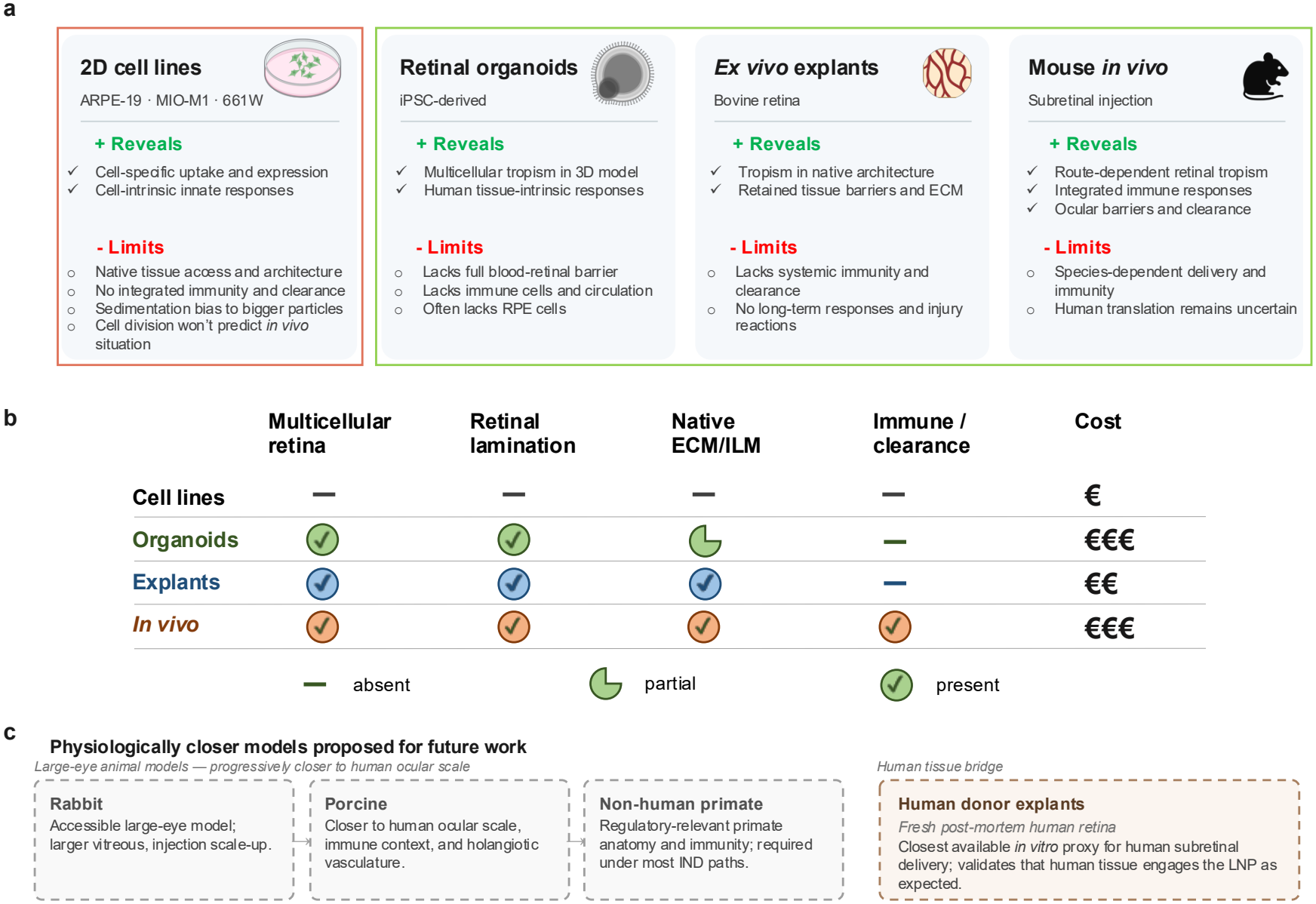
A tiered preclinical screening framework for retinal mRNA-LNP development. (a) Four preclinical platforms used in this study. From left to right: 2D retinal cell lines (ARPE-19, MIO-M1, 661W), human iPSC-derived retinal organoids, bovine *ex vivo* retinal explants, and mouse *in vivo* subretinal injection. For each platform, the questions it can answer (green, ‘+ Reveals’) and its principal blind spots (red, ‘-Limits’) are listed. (b) Matrix summarizing which translational features each platform recapitulates. Rows, platforms as in (a); columns, four barriers in the retina delivery: multicellular retinal composition, retinal lamination, native ECM/ILM, and immune cells/clearance, together with relative cost per experiment (€, low; €€, intermediate; €€€, high). (c) Physiologically closer models proposed for future work, shown as two parallel bridges to human retinal biology. *Left,* a large-eye animal ladder (rabbit → porcine → non-human primate) providing progressively closer proxies for human ocular anatomy, injection volume, and immune context. *Right,* human donor retinal explants as an *ex vivo* human-tissue bridge that avoids species differences in retinal architecture, cell-surface receptor expression, and lipid–protein interactions such as ApoE binding and complement activation, which limit the translational value of rodent models for LNP formulations. Dashed borders indicate models not evaluated in the present study.

The clearest example in our case was LNP E-1 (SM-102/DSPC). Although E-1 ranked only seventh of ten formulations in conventional cell-line assays, it emerged as the top-performing formulation in retinal organoids, *ex vivo* explants, and the mouse retina *in vivo*. While cell lines are useful for identifying formulations with strong uptake and intracellular delivery properties, they do not reproduce the barriers encountered in retinal tissue, including the complex tissue architecture, extracellular environment, and local immune responses. Importantly, cell lines actively divide, unlike post-mitotic neural tissues like the retina. Our findings support that formulations performing well in culture conditions are not necessarily those best suited for delivery to post-mitotic tissues such as intact retinal tissue.

Also, in cell culture, DOPE-containing formulations generally outperformed DSPC-containing formulations, likely due to their fusogenic properties, which enhance endosomal escape(59, 60). In contrast, the DOPE advantage largely disappeared in organoids and explants, where DSPC-containing formulations generally performed better. These more complex models introduce additional barriers, including extracellular matrices and multiple cell layers. One reason could be that DOPE-containing formulations were generally larger than their DSPC counterparts. While larger particles may benefit from enhanced sedimentation onto cells *in vitro*(61), they are expected to penetrate tissues less efficiently. This often-overlooked size bias may partly explain the discrepancy between cell culture and tissue models, particularly since the smallest formulation tested (C-1) was also the poorest performer *in vitro*. Together, these findings suggest that in complex retinal tissues, particle stability and tissue penetration become more important determinants of delivery efficiency than maximizing endosomal escape alone.

A previous study has shown the utility of iPSC-derived retinal organoids for assessing LNP mediated mRNA delivery(57). In our study, the shift in formulation ranking between cell lines and organoids further supports their value as an intermediate screening platform. However, organoids do not reproduce the photoreceptor outer-segment full structural complexity and photoreceptor-RPE interface of the intact retina. Most protocols yield no RPE (or only patches on one side), leaving photoreceptors exposed to culture medium rather than to a polarized RPE monolayer. As a consequence, outer segments remain short and immature without this support(62, 63), not reflective of the difficulty of having to pass thought their structural complexity, length and density when injecting the LNP subretinally *in vivo*. Organoids also lack vasculature and resident microglia(64). Therefore, organoid transfection alone cannot capture all the factors influencing LNP delivery *in vivo*.

The *ex vivo* explant model provided additional insight by revealing a pronounced disconnection between nanoparticle uptake and productive transfection. This observation is consistent with the previous work showing that although cellular uptake is crucial for successful mRNA delivery, downstream events, particularly endosomal escape, mRNA translation and protein maturation remain major rate-limiting steps. Interestingly, little to no Müller cell expression was detected in the explant model. This unlikely reflects an intrinsic inability of Müller cells to be transfected *ex vivo*, as previous studies have demonstrated efficient Müller glia transfection after intravitreal administration in retinal explants (65, 66). Müller glia span the full thickness of the retina, and their apical processes form the outer limiting membrane through complexes with photoreceptor inner segments, placing them in close proximity to formulations administered from the subretinal side. The relatively limited expression in explants may therefore reflect additional limitations of the model, including the absence of RPE support, loss of physiological perfusion, and the restricted experimental window imposed by declining explant viability.

*In vivo* subretinal administration introduced additional variables, including biodistribution within the injection bleb, interactions with the RPE, local immune responses, and formulation-dependent tolerability. Among the tested LNP formulations, LNP E-1 produced robust GFP expression across multiple retinal cell populations, particularly Müller glia and RPE, with additional photoreceptor labeling at the reduced dose. Since most IRDs primarily affect photoreceptors, improving photoreceptor targeting remains a key challenge for future LNP design. Interestingly, the distribution of GFP positive cells was not uniform across the treated retina and across the cell lines. These findings underscore the importance of evaluating multiple sections and biological replicates when assessing *in vivo* retinal cell type tropism.

Immunostaining for IBA1 and GFAP revealed local glial and inflammatory responses around the injected regions and Müller cell endfeet were clearly seen into the LNP-rich areas. This suggests that the preferential GFP expression observed in Müller glia at the injection site may, at least in part, be linked to reactive gliosis, as Müller glia play key roles in retinal repair and tissue homeostasis(67, 68). Similar activation of microglia and Müller glia has been reported around lipid-rich subretinal deposits such as drusen(69), indicating that locally concentrated LNPs may trigger related biological pathways. Reactive gliosis is characterized by Müller glial hypertrophy, increased GFAP expression, and morphological changes in their radial processes, which can contribute to glial barrier formation at sites of injury(70, 71). It should be noted that when this glial barrier is formed, this may restrict the distribution of LNPs into deeper retinal layers, thereby promoting local accumulation. Alternatively, reactive Müller glia may themselves be more susceptible to transfection than the surrounding neurons, leading to the same pattern of localized GFP expression.

An important consideration when comparing *in vitro*, *ex vivo*, and *in vivo* platforms is the extent to which differences in dose contribute to the observed transfection efficiency. LNP dosing is typically reported as the absolute amount of mRNA administered per condition, without accounting for the volume in which it is delivered. In the present study, cell cultures received 100 ng mRNA in 200 µL (0.5 µg/mL), organoids received 3 µg mRNA in 150 µL (20 µg/mL), explants received 1 µg mRNA in 5 µL (200 µg/mL), and *in vivo* injections delivered 20 ng mRNA in 1 µL (20 µg/mL). Consequently, the administered dose ranks as *in vivo* < cell culture < explants < organoids when expressed as absolute mRNA amount, whereas the concentration ranks as cell culture < organoids ≈ *in vivo* << explants. These differences in dosing alone are unlikely to explain the observed transfection patterns. Indeed, the most efficient transfection was observed in cell culture, despite the lowest applied concentration (0.5 µg/mL). Together, these findings indicate that transfection efficiency does not scale with mRNA concentration or administered dose across models, suggesting that access to target cells, rather than mRNA availability, is the primary factor limiting LNP-mediated transfection in complex retinal tissues.

In conclusion, rather than viewing throughput and physiological relevance as competing alternatives, we propose that each model should be used to answer a specific translational question. Rather than replacing *in vitro* screening with *in vivo* only selections, organoid and *ex vivo* models serve as more reliable screening platforms than cell lines before *in vivo* evaluation, facilitating the identification of formulations whose delivery performance translates across increasingly complex biological systems. Together, these findings provide a rationale for integrating complementary experimental models into retinal LNP development and suggest that this tiered approach may be applicable to other nucleic acid delivery systems in which tissue-specific barriers critically influence delivery outcomes.

## Methodology

### 1. Materials

The lipid SM-102 was purchased from MedChemExpress. The lipid DSPC (1,2-distearoyl-sn-glycero-3-phosphocholine), DOPE (1,2-dioleoyl-sn-glycero-3-phosphoethanolamine), cholesterol and DMG-PEG2000 (1,2-dimyristoyl-rac-glycero-3-methoxypolyethylene glycol-2000) were purchased from Avanti Research, (Alabaster, AL, USA). DiD (1,1’-Dioctadecyl-3,3,3’,3’-Tetramethylindodicarbocyanine, 4-Chlorobenzenesulfonate Salt), Quant-it^TM^ RiboGreen RNA Assay Kit, CO2 independent medium, N-2® supplement, Neurobasal®-A medium, B27® supplement, penicillin-streptomycin, papain, trypsin inhibitor, glutamine were purchased from Thermo Fisher Scientific (Merelbeke, Belgium).

### 2. mRNA production

Messenger RNA (mRNA) was prepared as previously described(72). Briefly, the pLMCT-tsluc plasmid encoding eGFP(73) (kindly provided by Prof. K. Breckpot, Vrije Universiteit Brussel, Belgium) was linearized with the appropriate restriction enzyme and purified using the QIAquick PCR Purification Kit (Qiagen, Venlo, the Netherlands). *In vitro* transcription was performed using the T7 MEGAscript Kit (Thermo Fisher Scientific) with N1-methylpseudouridine-5′-triphosphate (Jena Bioscience, Germany) and co-transcriptional capping reagents. The resulting capped, polyadenylated mRNA was treated with DNase I, precipitated with LiCl, and washed with 70% ethanol. RNA integrity was assessed by agarose gel electrophoresis, and the concentration was determined by absorbance at 260 nm.

### 3. LNP formulation

RNA-loaded lipid nanoparticles (LNPs) were prepared by ethanol dilution using an automated T-junction mixing device. The ionizable lipid, helper lipid, cholesterol, and DMG-PEG were dissolved in ethanol at a molar ratio of 50:10:38.5:1.5, respectively, to obtain a total lipid concentration of 5 mM. The fluorescent lipophilic dye DiD (1%) was added to the lipid phase as a tracer. Messenger RNA was dissolved in 25 mM sodium acetate buffer adjusted to pH 4.0. The ethanol-containing lipid phase and aqueous RNA phase were combined at an organic-to-aqueous flow-rate ratio of 1:3 (v/v) and a total flow rate of 20 mL min⁻¹. Immediately after formulation, the LNP suspension was dialyzed against a 1,000-fold excess volume of phosphate-buffered saline (PBS) for 6 h at 4 °C using a 12,000 molecular-weight-cutoff dialysis device (Pure-A-Lyzer Mini/Maxi Dialysis Kit, Sigma-Aldrich, USA) to remove residual ethanol and exchange the formulation buffer. The formulations were further concentrated by using 50 kDa molecular-weight-cutoff Amicon Ultra centrifugal filter units (Millipore, MA, USA).

The hydrodynamic size, polydispersity index, and zeta potential of the LNPs were measured in 20 mM HEPES buffer at pH 7.4 using a Zetasizer Nano ZS (Malvern Instruments Ltd., Worcestershire, UK). RNA concentration and encapsulation efficiency were determined using the Quant-iT RiboGreen RNA Assay Kit according to the manufacturer’s instructions. To quantify total RNA, LNPs were diluted in TE buffer containing 1% (v/v) Triton X-100 and incubated for 10 min at 37 °C to disrupt the nanoparticles and release the encapsulated RNA. Unencapsulated RNA was quantified in parallel by directly diluting intact LNPs in TE buffer without Triton X-100. Encapsulation efficiency was calculated by subtracting the amount of unencapsulated RNA from the total RNA content and expressing the resulting value as a percentage of the total RNA concentration.

### 4. *In vitro* cell culture and transfection

#### a. Cell line culture

Human retinal pigment epithelial ARPE-19 cells (ATCC CRL-2302; Manassas, VA, USA) were cultured in DMEM/F-12 (Gibco, Paisley, UK; Cat. No. 21331046) supplemented with 10% fetal bovine serum (FBS; HyClone, Cramlington, UK), 2 mM L-glutamine, and 2% penicillin–streptomycin (Gibco, Paisley, UK). The human Müller glial cell line MIO-M1 was kindly provided by Prof. Astrid Limb (Institute of Ophthalmology, University College London, UK). MIO-M1 cells were cultured in DMEM GlutaMAX (Gibco, Paisley, UK. Cat. No. 21885108), supplemented with 10% FBS, 2 mM L-glutamine, and 2% penicillin–streptomycin. The mouse cone photoreceptor-derived 661W cell line was kindly provided by Dr. Muayyad Al-Ubaidi (Department of Cell Biology, University of Oklahoma Health Sciences Center, Oklahoma City, OK, USA). The 661W cells were cultured in high-glucose DMEM (Thermo Fisher Scientific; Cat. No. 11965092) supplemented with 10% heat-inactivated FBS, 2% penicillin–streptomycin, 32 mg/L putrescine, 40 µg/L hydrocortisone 21-hemisuccinate, 0.004% β-mercaptoethanol, and 40 µg/L progesterone. All cell lines were maintained at 37 °C in a humidified atmosphere containing 5% CO₂ and passaged at approximately 90% confluence.

#### b. Cell line transfection with LNP-mRNA

All mRNA LNP formulations were screened for uptake and transfection efficiency in an *in vitro* transfection experiment. Therefore, ARPE-19 cells were seeded one day before transfection at a density of 1.5 × 10^4^ cells per well, MIO-M1 cells were seeded five days before transfection at a density of 8 × 10^3^ cells per well and 661W cells were seeded one day before transfection at a density of 2.5 × 10^3^ cells per well in 96-well plates. Transfection was performed by removing the cell culture medium from the cells and replacing it with fresh cell culture medium with 0.1 µg mRNA loaded LNPs. After 24 hours, cells were analysed for LNP uptake (DiD) and eGFP expression using a CytoFLEXTM Flow Cytometer (Beckman Coulter, Krefeld, Germany). NTC was included as the negative control for gating and background signal assessment. For formulation comparison, test LNPs were compared with the commercial benchmark LNP E-1 within each cell line using Dunnett’s multiple comparisons test by GraphPad Prism 10.2.3. Asterisks indicate statistical significance (P < 0.05, **P < 0.01, ***P < 0.001, ****P < 0.0001 versus commercial benchmark LNP E-1).

### 5. *Ex vivo* bovine retinal explant studies

#### a. Explant preparation

Bovine retinal explants were prepared as previously described(34). Briefly, fresh bovine eyes were collected in cold CO₂-independent medium, cleaned, disinfected with 20% ethanol, and bisected 1 cm below the limbus. After removing the anterior segment and vitreous, the posterior eyecup was filled with cold medium and flattened using three radial cuts. Retinal explants (5 mm) were punched with a corneal trephine (Beaver®) and gently separated from the underlying choroid.

#### b. Explant transfection and dissociation

1 µg of mRNA LNP were added dropwise on top of the 5 mm explants, in a volume sufficient to cover the central retina surface without overflow. After a 24-hour treatment, retina dissociation was conducted as previously described(74). In short, pairs of 5 mm explants were transferred to 15 mL tubes and digested for 20 min at 37 °C with papain (16.5 U/mL) activated with cysteine and supplemented with DNase I. Digestion was stopped with TrypsINH containing DNase I. Explants were gently triturated, allowed to settle briefly, and the cell-containing supernatant was collected repeatedly until the tissue was fully dissociated. Viability was initially assessed by trypan blue exclusion. Cells were then centrifuged, resuspended in cold flow buffer, stained with propidium iodide for 30 min at 4 °C, washed, and analyzed using a CytoFLEXTM Flow Cytometer. Retinal cell suspensions were separately stained for Müller glial, rod, and photoreceptor markers. Following fixation, permeabilization, and blocking, cells were incubated overnight at 4 °C with primary antibodies against glutamine synthetase, rhodopsin, or recoverin (each at 1:250). Cells were subsequently incubated for 1 h on ice with Alexa Fluor 488- or 568-conjugated anti-mouse secondary antibodies (1:500) under gentle agitation. After washing, cells were resuspended in cold flow buffer and analyzed by flow cytometry.

### 6. Retinal organoids

#### a. RO differentiation

Retinal organoids were generated using our previously described adherent hiPSC differentiation protocol(75, 76). The hiPSC line (clone 5F) was reprogrammed from adult human Müller glial cells of a healthy donor. Cells were expanded to 80% confluency in TeSR-E8, then switched to FGF2-free TeSR-E6 medium (STEMCELL Technologies) to induce spontaneous differentiation, with N2 supplement added after 2 days to drive neuroectodermal commitment. On day 28, self-forming neural-like structures were manually isolated and transferred to 24-well plates in pro-neural medium (DMEM/F12 1:1 with L-glutamine, 1% MEM non-essential amino acids, 2% B27, 10 U/mL penicillin, 10 μg/mL streptomycin). FGF2 was withdrawn 7 days later. From day 84 onward, organoids were maintained in pro-neural medium containing 2% B27 without vitamin A. Media was refreshed every 2–3 days throughout differentiation. Organoids used for cytotoxicity and immunostaining analyses came from a single differentiation batch; those used for editing efficacy came from three independent batches.

#### b. RO transfection, fixation and cryosectioning

At day 150, 50 μL of LNPs diluted in culture medium to reach the target mRNA concentration was gently applied on top of the organoids. Four hours post-transfection, 100 μL of retinal organoid medium was added to each well, and organoids were incubated for 48 h at 37 °C. Organoids were then fixed in 4% formaldehyde for 1 h at 4 °C, cryoprotected overnight in PBS containing 30% sucrose, embedded in PBS with 7.5% gelatin and 10% sucrose, and frozen in isopentane at −50 °C. Vertical sections (10 μm thick) were cut on a CM1950 cryostat (Leica Biosystems).

### 7. *In vivo* mouse studies

#### a. Animals and ethical approval

Animal experiments were performed using wild-type female C57BL/6J mice of 8 – 9 weeks old at the start of the experiment. All animal experiments were realized in accordance with the NIH Guide for Care and Use of Laboratory Animals (National Academies Press, 2011). The protocols were approved by the Local Animal Ethics Committees and conducted in accordance with Directive 2010/63/EU of the European Parliament. The project was evaluated by the CEEA 05 (Ethical Committee in Animal Experimentation 05) and approved by the MESRI (“Ministère de l’Enseignement Supérieur, de la Recherche et de l’Innovation, “ France). The approval number of the projects from the animal facility is: B-75-12-02. The number of animals (n) used in each experiment is indicated in the figure legends.

### b. Subretinal injection

Mice were anesthetized by isoflurane inhalation (Isorane, Axience) and their pupils were dilated. Subretinal injections were performed unilaterally at 8-9 weeks old under an operating microscope (Leica Microsystems) using a Hamilton syringe fitted with a 33-gauge blunt needle (World Precision Instruments), delivering 1 μL of PBS or LNP suspension. Ophthalmic ointment (Fradexam, TVM) was applied post-operatively. Eyes with extensive subretinal hemorrhage were excluded from analysis. At the experimental endpoint, animals were euthanized by CO₂ inhalation followed by cervical dislocation.

### c. *In vivo* imaging

Mice were anesthetized by isoflurane inhalation (Isorane, Axience), and pupils were dilated with 0.5% tropicamide (Mydriaticum, Théa) and 5% phenylephrine hydrochloride (Neosynephrine, Europhta). Ophthalmic lubricant (Lubrithal, Dechra) was applied throughout the procedure. Bright-field and fluorescence fundus images were acquired using a Micron IV retinal imaging system (Phoenix Micron) at 2 and 7 days post-injection. Optical coherence tomography (OCT) scans (1000 A-scans, 100 B-scans, 1.4 × 1.4 mm; Bioptigen Envisu R2200) were acquired at the same time points.

Hyperreflective dots in the vitreous were interpreted as cellular infiltrates. AVI-format OCT recordings were imported into Fiji/ImageJ and converted into image stacks comprising 100 serial B-scan frames. To limit oversampling of adjacent sections, only one every tenth frame was selected, resulting in 10 evenly distributed cross-sections per recording (frames 1, 11, 21, 31, 41, 51, 61, 71, 81, and 91). On those images, manual hyperreflective infiltrating cell in front of the retina were quantified in Fiji/ImageJ to provide a total count per scan.

For the retinal thickness quantification, OCT B-scans were analyzed in ImageJ/Fiji on one selected image with the optic nerve head (ONH) in the middle. Retinal thickness was measured manually, drawn perpendicular to the retinal layers from the internal limiting membrane (ILM) to the photoreceptor outer segment, excluding the RPE, at six positions relative to the ONH, three on each side at 200 μm intervals (±200, ±400, ±600 µm). Position-level measurements that could not be obtained due to retinal detachment, vitreous hemorrhage, poor image quality, or non-identifiable retinal boundaries were retained as missing values and not imputed (approximately 10% of OCT images from the 0.2 μg dosage batch). Mean retinal thickness per eye, calculated from all valid position-level measurements was analyzed. For comparisons between treatment groups and the PBS control, estimated marginal means were contrasted using Dunnett-type multiple-comparison adjustment. All statistical analyses were performed in R version 4.6.0.

### d. Tissue harvest, fixation, cryosectioning and wholemount preparation

Eyes were enucleated and post-fixed in 4% PFA for 1 h. For cryosectioning, the anterior segment was removed, and the resulting eye cups were fixed for an additional 1 h, cryoprotected through a graded sucrose series, embedded in Tissue-Tek® O.C.T. compound (Sakura Finetek, Berchem, Belgium), and frozen at −40 °C. Sections (12 μm) were cut on a cryostat (Leica Biosystems, Diegem, Belgium). For whole-mount preparation, eyes were fixed in 4% PFA for 1 h at room temperature. Under a dissecting microscope, the cornea, lens, and vitreous were removed, and the neural retina was carefully separated from the RPE–choroid–sclera complex. Four radial incisions were made from the periphery toward the optic nerve head to allow the retinas to lie flat, and the flattened retinas were processed for immunostaining as free-floating tissue. The remaining RPE–choroid–sclera eyecups were flattened by making four radial incisions to create a petal shape with the RPE facing upward. Flattened eyecups were processed for immunostaining as free-floating tissue.

### 8. Immunohistochemistry and imaging

#### a. Immunohistochemistry

For retinal organoids, sections were stained for eGFP in combination with cellular retinaldehyde-binding protein (CRALBP). Cryosections were incubated overnight with an anti-GFP antibody (1:500; Abcam, ab13970) together with an anti-CRALBP antibody (1:1000; Abcam, ab15051), followed by incubation with an Alexa Fluor 488-conjugated secondary antibody (1:500; ThermoFisher, A78948) and an Alexa Fluor 568-conjugated secondary antibody (1:500; ThermoFisher, A11004). 4′,6-Diamidino-2-phenylindole (DAPI) was used as a nuclear counterstain.

For mouse retinal samples, sections were stained for eGFP in combination with glutamine synthetase or recoverin, glial fibrillary acidic protein (GFAP), or ionized calcium-binding adapter molecule 1 (IBA1). For eGFP co-staining, cryosections were incubated overnight with an anti-GFP antibody (1:5000; Abcam, ab13970) together with either anti-glutamine synthetase (1:500; Merck, MAB302) or anti-recoverin (1:3000; Millipore, AB5585), followed by incubation with an Alexa Fluor 488-conjugated secondary antibody (1:250; ThermoFisher, a78948) and an Alexa Fluor 568-conjugated secondary antibody (1:250; ThermoFisher). 4′,6-Diamidino-2-phenylindole (DAPI) was used as a nuclear counterstain. For GFAP staining, antigen retrieval was performed in heated citrate buffer (95 °C, 20 min). Sections were then blocked and incubated overnight with an anti-GFAP antibody (1:1000; Dako, Z0334), followed by an Alexa Fluor 555-conjugated secondary antibody (1:200; ThermoFisher, ab31572) and DAPI. For IBA1 staining, antigen retrieval was performed in heated Dako buffer (95 °C, 20 min; Agilent, Santa Clara, CA, USA) using a pre-treatment module (Thermo Fisher Scientific, Merelbeke, Belgium). Cryosections were subsequently incubated for 20 min in 0.3% hydrogen peroxide, blocked, and incubated overnight with an anti-IBA1 antibody (1:2000; Fujifilm Wako Chemicals, 019-19741). A biotin-conjugated secondary antibody (1:300; ThermoFisher, Cat# 18743, or 1:300; Dako, E0432) was applied for 45 min, followed by streptavidin–horseradish peroxidase (1:100; Dako, P0397) for 30 min. Finally, cyanine 3 tyramide signal amplification was performed according to the manufacturer’s instructions (Akoya Biosciences, Marlborough, MA, USA).

#### b. Confocal microscopy and image quantification

Imaging was performed with a Nikon A1R Confocal microscope (Nikon Belux, Brussels, Belgium) using a 10x, 20x or 40x air objective.

GFP expression in retinal organoids was quantified using three-dimensional approaches, the full confocal z-stack datasets were analyzed in Python. Volumetric GFP signal intensity was quantified across the full stack and normalized to the corresponding DAPI signal to correct for differences in organoid size and tissue content between samples. This analysis yielded total GFP volumetric intensity and DAPI-normalized GFP volumetric intensity. All images within the same experiment were acquired using identical microscope settings and analyzed using fixed and consistent parameters. Organoid-level measurements were first obtained for each sample and then averaged within each independent biological replicate before statistical analysis

For mouse retinal tissue, cryosections were screened for GFP fluorescence, and sections within the transduction zone (defined by detectable GFP signal) were quantified. This sampling strategy was chosen because subretinal injection produces a localized bleb, and sections outside the delivery zone do not reflect transduction efficiency. Individual images from the full confocal z-stack were analyzed in Python. GFP expression in each of the three target cell populations was also semi-quantitatively scored on a 0–3 ordinal scale by two independent observers (0, no GFP⁺ cells; 1, rare, few scattered cells; 2, moderate, clearly present with patchy or partial coverage across the transduction zone; 3, abundant, majority of cells of that type GFP⁺), with 5–7 eyes analyzed per group. For all analysis, statistical analyses were performed in GraphPad Prism. Data are presented as mean ± SD, and statistical comparisons were performed using one-way ANOVA followed by Tukey’s multiple comparisons test. A p value < 0.05 was considered statistically significant.

## Supporting information

Supplemental results

## Acknowledgements

This work was supported by Inserm, Sorbonne Université, the LabEx LIFESENSES (ANR-10-LABX-65) and the IHU FOReSIGHT (ANR-18-IAHU-0001), both supported by French state funds managed by the Agence Nationale de la Recherche within the France 2030 programme, AFM-Téléthon (ID 28641), the Paris Île-de-France Region (DIM C-BRAINS and DIM BioConvS) and KU Leuven Research Council (C16/26/003). J.P. was supported by the Fondation pour la Recherche Médicale (SPF201909009287) and the Foundation Fighting Blindness (PPA-0922-0840-INSERM). W.L. was supported by the China Scholarship Council and the Brightfocus foundation (G2023002F). The Research Foundation Flanders is acknowledged for project fundings (G072926N, G036726N), and travel grant (K126826N). M.E. would like to acknowledge Tom Clancy Professorship fund.

Microsoft Copilot (Microsoft Corporation, powered by Open AI GPT-5 series models) was used to assist with English language editing and improving the clarity and readability of the manuscript. The authors directed the use of the tool, critically reviewed and verified all AI-generated suggestions, and take full responsibility for the final manuscript content.

