## Supplemental results for "Bridging *in vitro*, organoid, *ex vivo*, and *in vivo* models reveals divergent lipid nanoparticle performance for mRNA delivery"

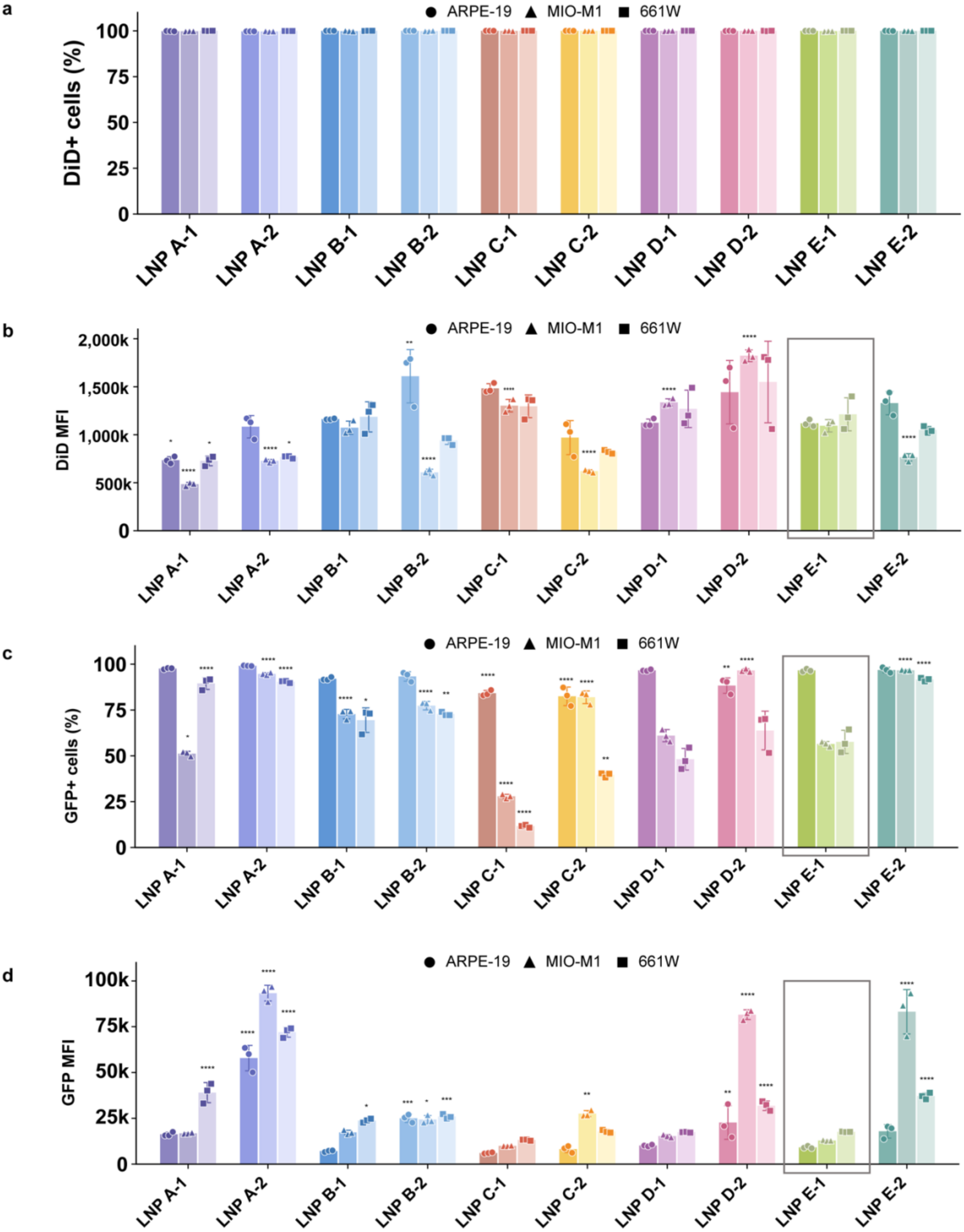


**Figure S1. Flow cytometry quantification of LNP uptake and eGFP transfection across three retinal cell lines.**

(a) Percentage of $DiD^+$ cells for the 10 LNP formulations in ARPE-19 (●), MIO-M1 (▲), and 661W (■) cells, 24 h after exposure to 0.1 µg mRNA per well.

(b) DiD mean fluorescence intensity (MFI) for the 10 LNP formulations in the same three cell lines.

(c) Percentage of $GFP^+$ cells for the 10 LNP formulations in the same three cell lines.

(d) GFP MFI for the 10 LNP formulations in the same three cell lines.

Data are mean ± SD; $n = 3$ wells per condition. Within each cell line, each formulation was compared to the SM-102 benchmark (LNP E-1) by one-way ANOVA with Dunnett's post-hoc test. *$p < 0.05$, **$p < 0.01$, ***$p < 0.001$, ****$p < 0.0001$ vs. LNP E-1 within the same cell line.

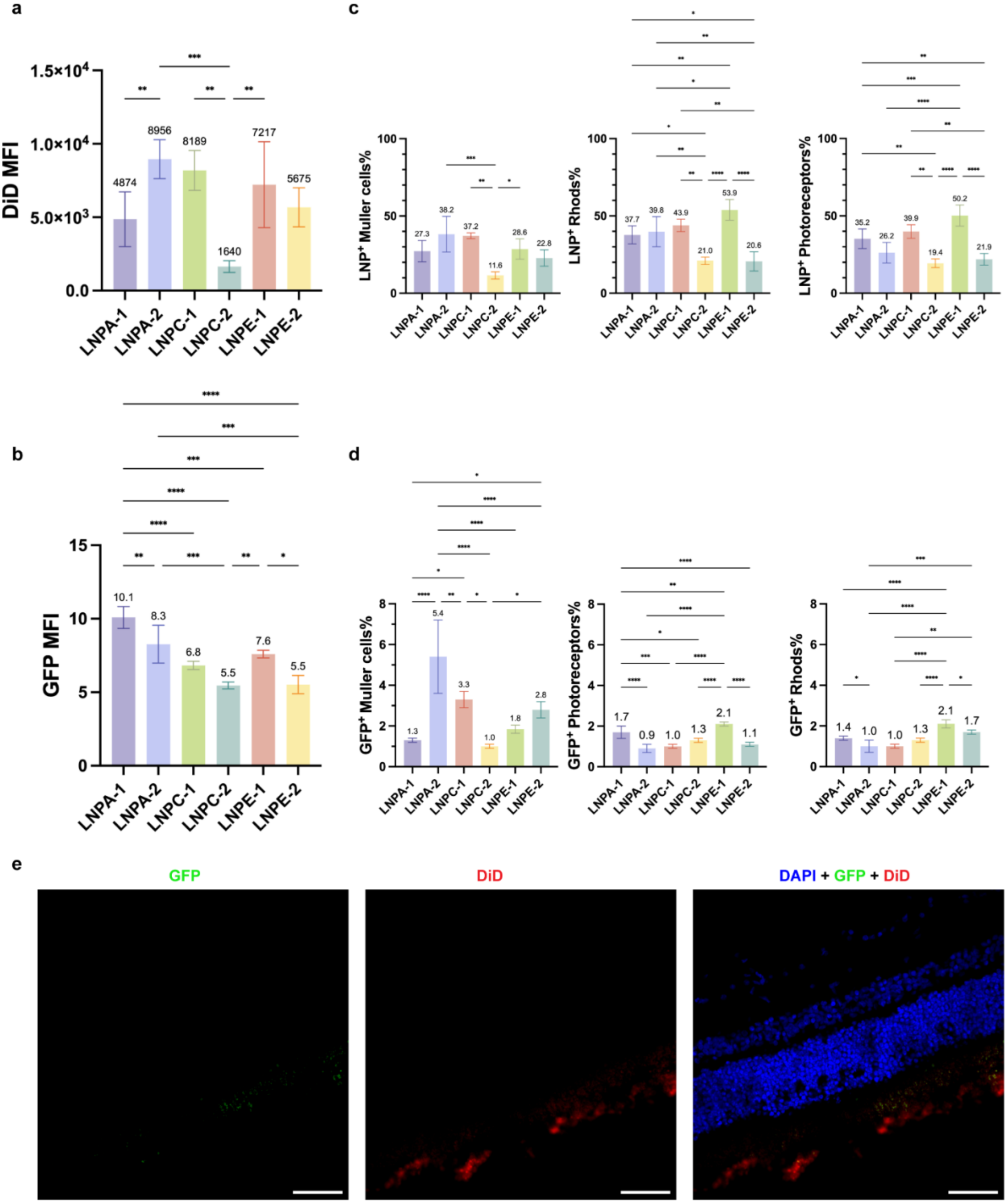


**Figure S2. Flow cytometry and imaging data from the *ex vivo* bovine explant screen.**

(a, b) DiD and GFP mean fluorescence intensity (MFI) across the six LNP formulations (A-1, A-2, C-1, C-2, E-1, E-2) in dissociated bovine retinal cells, 24 h after LNP exposure.

(c) Cell-type-specific LNP biodistribution. Bar graphs show the percentage of $DiD^+$ ($LNP^+$) cells within each antibody-defined population: (i) Müller cells ($GS^+$), (ii) rods ($Rhodopsin^+$), and (iii) photoreceptors ($Recoverin^+$, rods and cones combined).

(d) Cell-type-specific GFP expression. Bar graphs show the percentage of $GFP^+$ cells within each antibody-defined population: (i) Müller cells ($GS^+$), (ii) rods ($Rhodopsin^+$), and (iii) photoreceptors ($Recoverin^+$, rods and cones combined).

(e) Representative confocal images of immunostained bovine retinal explants. *Left,* GFP channel only. *Middle,* DiD channel only. *Right,* merged (DAPI + GFP + DiD). Scale bar, 50 μm.

Data in (a–c) are mean ± SD; $n$ = 3–8 independent retinal explants per condition. One-way ANOVA with Tukey's post-hoc test for all pairwise comparisons. $*p < 0.05$, $**p < 0.01$, $***p < 0.001$, $****p < 0.0001$.

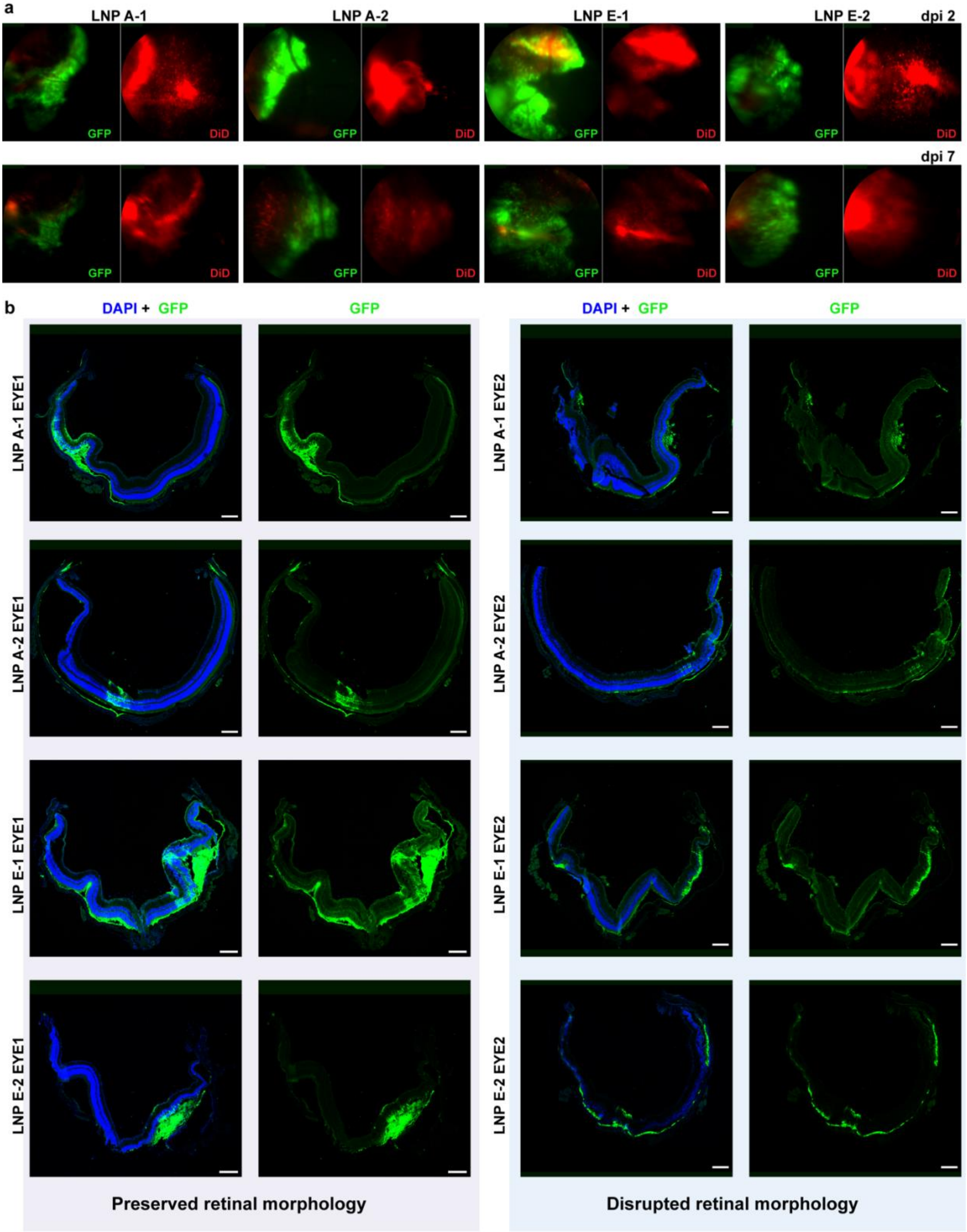



**Figure S3. *In vivo* retinal expression at the 0.2 µg pilot dose (dose-reduction rationale).**

(a) Representative Micron IV fundus images at day 2 and day 7 post-injection for each treatment group. GFP expression is shown in green; DiD-labeled LNP signal is shown in red.

(b) Representative 10× confocal cross-sections showing GFP expression across retinal layers; two representative eyes are shown per treatment group: one showing preserved retinal morphology, and another showing disrupted retinal morphology. For each eye, two panels are shown: *Left,* merged (DAPI + GFP). *Right,* GFP channel only. Scale bar, 200 µm. DAPI, nuclei (blue); GFP, transgene expression (green).

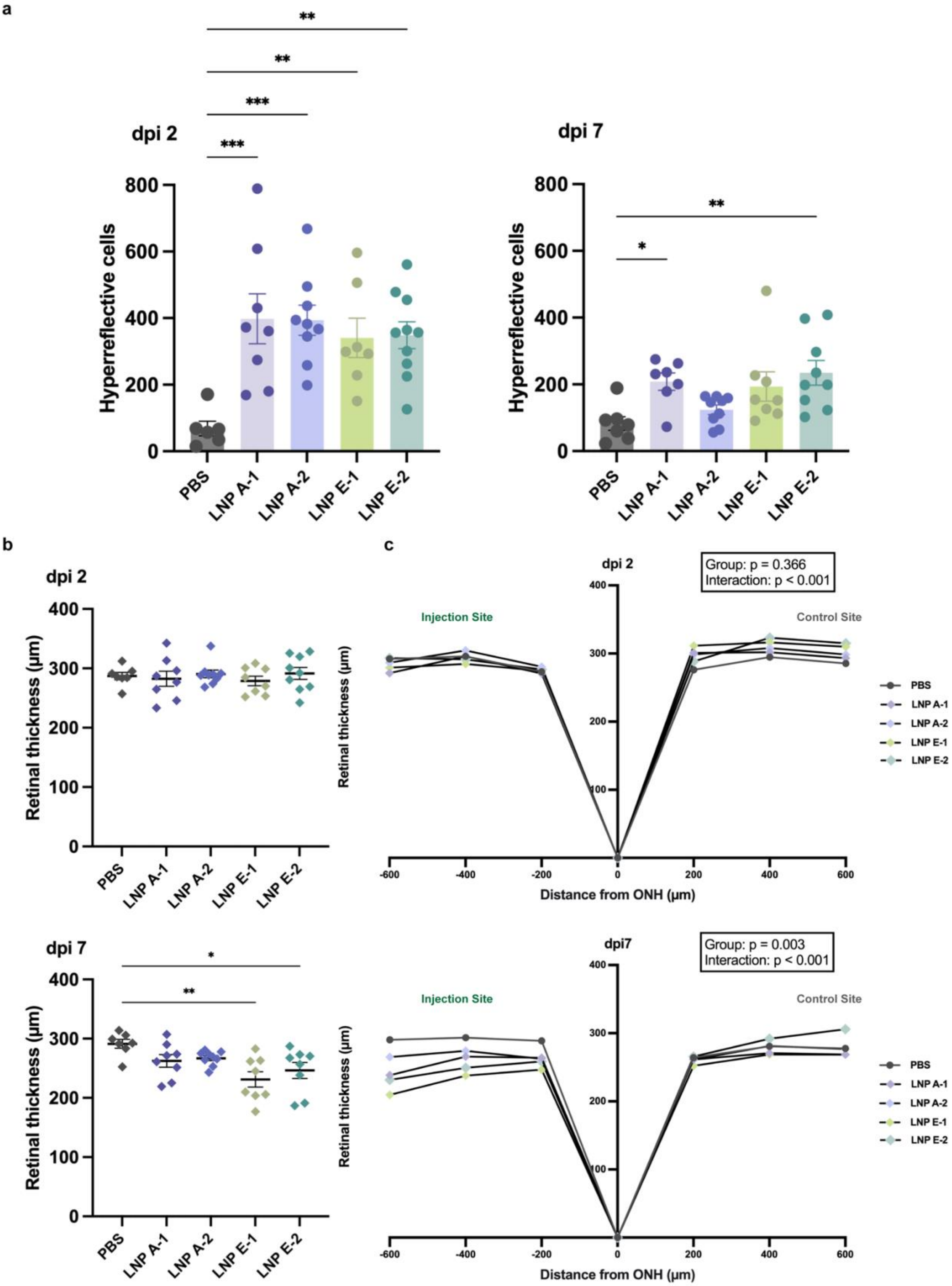


**Figure S4. Longitudinal safety assessment by OCT at the 0.2 µg pilot dose.**
(a) Quantification of vitreous infiltrating leukocytes from OCT B-scans at day 2 ($n$ = 6–10 eyes per group) and day 7 ($n$ = 7–9 eyes per group) post-injection.

(b) Injection-side neural retinal thickness at day 2 ($n$ = 7–9 eyes per group) and day 7 ($n$ = 7–9 eyes per group) post-injection (dpi2 and dpi7), averaged across the three injection-side positions (−600, −400, and −200 µm from the ONH) after mirroring left eyes to match right-eye orientation.

(c) Position-resolved neural retinal thickness at all six measurement points at day 2 ($n$ = 7–9 eyes per group) and day 7 ($n$ = 7–9 eyes per group) post-injection. Linear mixed-effects model with eye as a random effect; Dunnett-adjusted comparisons vs. PBS.

Data in (a–b) are presented as mean ± SD. Data in (c) are presented as mean only, error bars are omitted for clarity. Each point represents one eye. Statistical analysis for (a, b): one-way ANOVA with Dunnett's post-hoc test, each formulation vs. PBS. *$p < 0.05$, **$p < 0.01$, ***$p < 0.001$; ns, not significant.

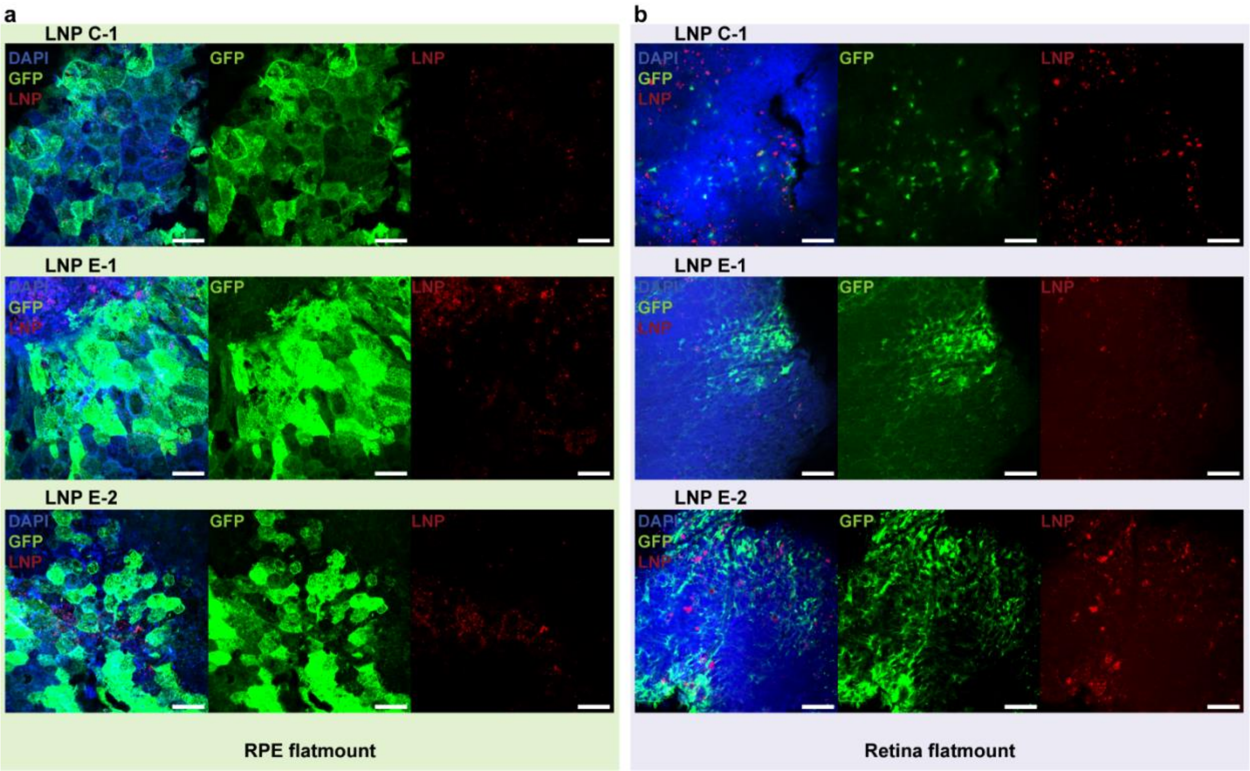


**Figure S5. High-magnification analysis of *in vivo* transgene expression following subretinal delivery of LNP formulation at a 0.02 µg dose.**

(a) RPE whole mounts imaged at 40x magnification. Left panels show merged images of DAPI, GFP, and LNP signals, middle panels show the GFP channel alone, right panels show the LNP signal alone.

(b) Neural retina whole mounts imaged at 40x magnification. Left panels show merged images of DAPI, GFP, and LNP signals, middle panels show the GFP channel alone, right panels show the LNP signal alone.

Scale bar, 50 µm. DAPI, nuclei (blue); GFP, transgene expression (green); DiD, LNP biodistribution (red).

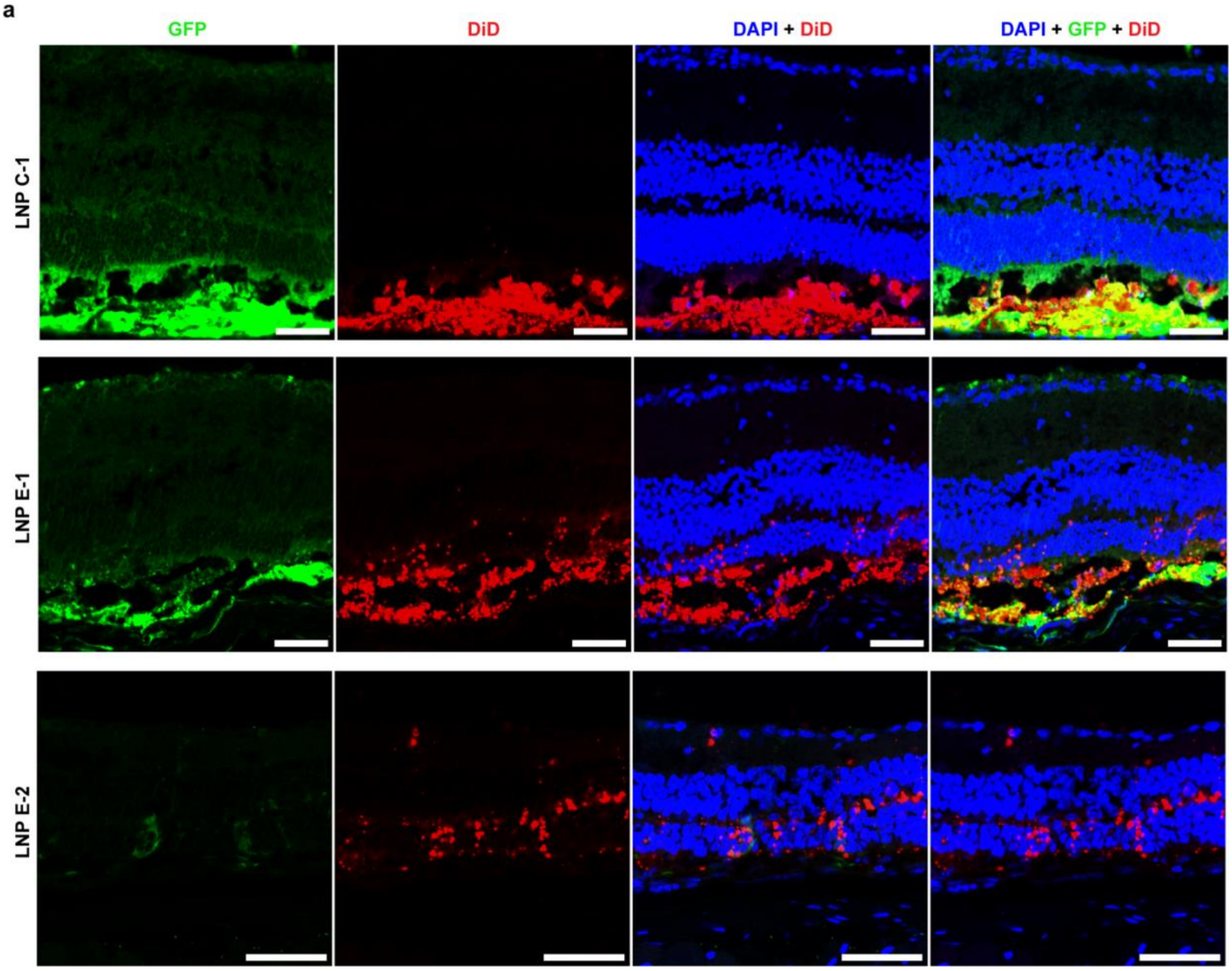


**Figure S6. Additional examples of LNP biodistribution and focal subretinal deposits following subretinal delivery at the 0.02 µg dose.**
(a) Representative confocal images showing radial penetration of DiD-labeled LNPs from the subretinal space toward the inner retina at day 7 post-injection. *Left,* GFP channel only. *Middle-left,* DiD channel only. *Middle-right,* merged (DAPI + DiD). *Right,* merged (DAPI + GFP + DiD). 40×; scale bar, 50 µm. DAPI, nuclei (blue); GFP, transgene expression (green); DiD, LNP biodistribution (red).
